# Multivariable Risk Scores and Digital-Twin Cohorts for Animal Welfare

**DOI:** 10.64898/2026.12.17.774185

**Authors:** Muhammad Imran Khan, Benjamin Schulz, Xianbin Zhang, Steven Roger Talbot, Brigitte Vollmar, Dietmar Zechner

## Abstract

Humane endpoint decisions aim to minimize animal suffering while supporting robust preclinical science. However, methods for identifying early predictors of humane endpoints are rarely compared. We juxtaposed a Cox-proportional hazards (Cox-PH)-based linear predictor score (LPS) with a random survival forest (RSF)-based AutoScore (AS), and used digital-twin cohorts to identify additional survival predictors. Using a pancreatic cancer model, Cox-PH identified distress score and body weight as significant predictors, whereas digital twins additionally revealed burrowing. RSF independently selected all three variables. At the median cut-off, both scores flagged all non-survivors, with a median first-warning lead time (FWLT) of 3.25 days and a false-positive rate (FPR) of 0.33 (LPS) and 0.38 (AS). The 95th percentile cut-offs reduced FPR to 0.00 but shortened median FWLT to 0.25 days. These findings suggest that no single cut-off optimizes false-positive rate and lead time and that RSF and digital twins identify the same additional predictors beyond Cox-PH.

## INTRODUCTION

The humane endpoint is commonly defined as the scientifically justifiable time point at which an animal is experiencing, or is predicted to experience, severe suffering and should therefore receive treatment, be monitored intensively, or be removed from a study by euthanasia [1, 2]. To align with the Three Rs framework, researchers must anticipate this point rather than react only once terminal distress is observed [2, 3]. Searching for earlier humane endpoints is therefore important, because validated early markers of impending death spare animals the terminal distress while the study objectives are still met [2]. However, in practice, endpoint decisions remain observer-dependent and often rely on heuristics such as the conventional ≥20% body-weight-loss criterion, whose predictive performance and balance of sensitivity and specificity are seldom quantified [4, 5].

Because mice conceal pain and illness, single clinical signs often fail to capture true physiological decline [6]. Effective monitoring requires composite indicators [5–8], including body weight, distress scores, and behavioral assessments like burrowing and nesting. Recent studies have combined several of these measures and indicate that multivariate severity scores capture distress more robustly than single measures [9–11]. However, they lack prospective survival-linked risk scores, and do not benchmark performance against a Cox-proportional hazards (Cox-PH) model or user-friendly integer scoring systems.

Two multivariable survival approaches can bridge this gap, each combining several welfare variables into one survival-linked risk score. The classical Cox-PH model [12] yields a continuous linear predictor score (LPS), a prognostic index of each animal’s instantaneous relative hazard [13]. The more recent AutoScore-Survival approach [14] uses random survival forests (RSF) to rank and select variables and a Cox-PH model to derive an integer point score, the AutoScore (AS). Simulation work suggests that Cox-PH models hold up better when events are few, and RSF when datasets are large and interactions are non-linear [15].

However, using either score for determining early humane endpoints requires selecting a cut-off threshold, which introduces a strict trade-off: prioritizing early detection inevitably increases false positives. Ethically, a false positive may trigger premature euthanasia, meaning the animal must be replaced for the study to meet its objectives, thereby increasing total animal use rather than reducing it [2, 3]. Furthermore, in the small cohorts typical of these studies, it is difficult to distinguish a non-predictive welfare variable from an underpowered one. Simulating synthetic or digital-twin cohorts from the fitted survival model itself offers one way to address this issue, by showing how estimation precision improves as sample size grows [16, 17]. Such twin cohorts cannot replace real data and external validations [13, 18], but can be used to estimate the cohort size a non-significant variable would need to reach significance.

Here we apply both scores, LPS and AS, to a metastasizing pancreatic ductal adenocarcinoma (PDA) model, in which humane endpoints were detected over several weeks [19, 20]. We analyzed five welfare variables measured at specific time points: distress score, body weight, burrowing activity, nesting behavior and body temperature. Our objectives were to:

i. identify the primary predictors of survival,
ii. derive and compare two multivariable risk scores, Cox-PH model-based LPS and RSF-based AS,
iii. characterize the practical dilemmas of threshold selection for early endpoint prediction,
iv. use replicate digital-twin cohorts in a sample-size sensitivity analysis to estimate the cohort size each non-significant variable would need to reach significance.

## RESULTS

### Distress score and body weight predict survival

The PDA cohort comprised 40 mice, 24 survivors (60%) and 16 non-survivors (40%). In total there were 117 observations. First, the proportional hazards (PH) assumption was checked, and then variable significance was identified using a multivariable Cox-PH model. All five variables met the PH assumption (all PH test p-values > 0.05). The model discriminated well (Harrell’s concordance index [C-index] = 0.93; Table 1). Only two predictors were significantly associated with survival: distress score, where each additional (+1) distress point increased the hazard by 24% (hazard ratio [HR] = 1.24, 95% confidence interval [CI] 1.17–1.32, p < 0.001), and body weight, where each percentage point gained lowered the risk by 15% (HR = 0.85, 95% CI 0.79–0.92, p < 0.001), equivalent to an 18% increase per percentage point lost (the reciprocal hazard ratio, 1/0.85 = 1.18) [21]. Burrowing (HR = 0.99, p = 0.09), nesting (HR = 1.01, p = 0.94) and temperature (HR = 0.96, p = 0.55) were not significantly associated with survival (Table 1).

**Table 1.** Multivariable Cox-PH model in original cohort (N = 40 mice, 117 observations). C-index = 0.930.

| **Variable** | **β** | **HR (95% CI)** | **p-value** | **significance** | **% change in hazard per +1 unit** |
|---|---|---|---|---|---|
| Burrowing | −0.01 | 0.99 (0.98–1.00) | 0.09 | ns | −1% |
| Body weight | −0.16 | 0.85 (0.79–0.92) | <0.001 | *** | −15% |
| Distress score | +0.22 | 1.24 (1.17–1.32) | <0.001 | *** | +24% |
| Nesting | +0.01 | 1.01 (0.84–1.21) | 0.94 | ns | +1% |
| Temperature | −0.04 | 0.96 (0.85–1.09) | 0.55 | ns | −4% |

Note: β, regression coefficient; HR, hazard ratio; CI, confidence interval; ns, not significant; \*\*\*, p < 0.001; %, percentage change in hazard per unit increase.

### Evaluation of digital-twin replication cohorts

To estimate the cohort size each of the three non-significant variables would need to reach significance, digital-twin cohorts of increasing size (N = 50–2000) were created in a sample-size sensitivity analysis, without using additional real animals. Each cohort was replicated 200 times to evaluate which proportion of replicates reaches a significance of <0.05. Across the replicates, burrowing reached p < 0.05 in 89.5% of the N = 200-animal cohorts (Fig. 1), making N = 200 the smallest cohort size tested at which any of the non-significant variables from the original cohort exceeded 80% power. This suggests that about 200 animals would be needed to reliably detect the effect of burrowing. Temperature and nesting did not reach 80% power at any cohort size tested (Fig. 1).

**Fig. 1.**
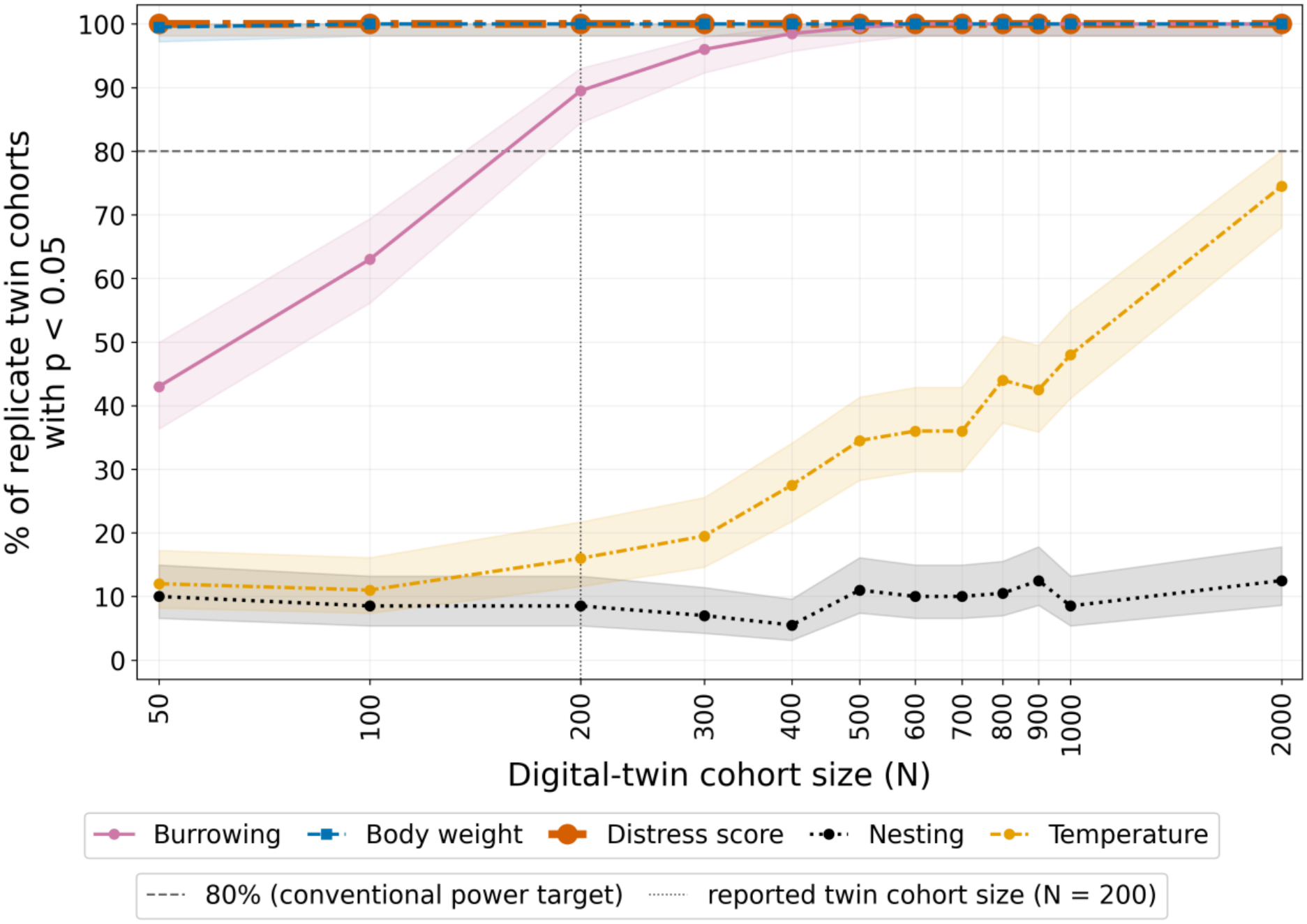
Reproducibility of statistical significance across digital-twin cohort sizes. For each variable, the percentage of 200 replicate twin cohorts that reached p < 0.05 is shown for cohort sizes from N = 50 to N = 2000. Shaded bands are 95% Wilson confidence intervals. Body weight and distress score overlap at ∼100% across all cohort sizes.

Because 200 was the smallest digital-twin cohort size at which burrowing was detected reliably, a single 200-animal twin cohort was therefore compared in detail with the original data. This twin cohort closely reproduced the real data throughout, since means and standard deviations correlated very well (R^2^ ≥ 0.999) between original animal data and this twin cohort (fig. S1). The pairwise correlations between the five welfare variables were also reproduced (R^2^ = 0.994). In a multivariable Cox-PH model, body weight and distress score remained significant in this twin cohort (HR 0.86 and 1.28, both p < 0.001; table S1). The HRs were very similar to the original data (HR 0.85 and 1.24, Table 1). Burrowing was non-significant in the original cohort (HR = 0.99, p = 0.09), but reached significance in the twin cohort (HR = 0.99, p < 0.001). The change in burrowing significance was driven mainly by a 2.2-fold smaller standard error (SE) of the regression coefficient β (0.0066 in the original cohort vs 0.0030 in the N = 200 twin cohort).

### Multivariable evaluation by LPS

The LPS, derived from the Cox-PH regression, combined the information from all five variables into a single score. The distress score and body weight alternated as the main contributors to the hazard (table S2). To evaluate its predictive quality, the LPS was then stratified by outcome. Indeed, the LPS separated surviving from non-surviving mice well (fig. S2). To find the optimal balance between false alarms (false-positive rate, FPR) and lead time to intervene (first-warning lead time, FWLT), we compared five different cut-offs. The five cut-offs, J-optimal (highest Youden’s index J; LPS = −0.94), median (−0.03), lowest p (smallest log-rank p-value; 2.56), 85th percentile (3.06), and 95th percentile (4.31), were taken from the LPS of all 117 observations (fig. S3). Performance per cut-off was then summarized per animal (Table 2). With the J-optimal cut-off (LPS = −0.94), all 16 non-survivors were flagged as true positives (TP), with a median FWLT of 3.25 days (range 0.25–14.25), at the cost of 10 false positives (FPR 0.42, accuracy 0.75). The median cut-off (LPS = −0.03) also flagged all 16 TPs, with the same median FWLT of 3.25 days (range 0.25–5.25), but it produced fewer false positives (FPR 0.33, accuracy 0.80). Using the lowest p-value cut-off (LPS = 2.56) yielded the best accuracy (0.95) with only two false positives (FPR 0.08) and still flagged every non-survivor as TP, but only shortly before the endpoint (median FWLT 0.25 days, range 0.25–1.25 days). At the 85th percentile (LPS = 3.06), the FPR also remained 0.08 and the median FWLT was 0.25 days. At the 95th percentile (4.31), false positives fell to zero, but 10 of 16 non-survivors were not detected (accuracy 0.75, Table 2). Overall, the three stricter cut-offs (lowest p-value, the 85th and 95th percentiles) reduced false positives (from 8 at median cut-off to 2 or 0, Table 2), but shortened the median FWLT to 0.25 days. At that time point, the animals were already in terminal decline, leaving little time to intervene before severe suffering. Applying the same five cut-offs to the 200-animal digital-twin cohort reproduced this pattern (Table 2): the median FWLT was identical at every cut-off and differed only in its maximum at the J-optimal (16.25 vs 14.25 days) and the median cut-off (8.25 vs 5.25 days), while FPR and accuracy differed only by ≤0.03 compared to the original cohort throughout.

**Table 2.** Linear predictor score (LPS) risk stratification per animal at five LPS cut-offs, in the original cohort and in the 200-animal digital-twin cohort.

|  |  | **Original cohort<br>(N = 40; 24 survivors, 16 non-survivors)** |  |  |  |  | **Digital-twin cohort<br>(N = 200; 135 survivors, 65 non-survivors)** |  |  |  |  |
| **Threshold** | **LPS cut-offs** | **FP (n)** | **TP (n)** | **FPR** | **Acc.** | **median FWLT (min, max)** | **FP (n)** | **TP (n)** | **FPR** | **Acc.** | **median FWLT (min, max)** |
|---|---|---|---|---|---|---|---|---|---|---|---|
| J-optimal | −0.94 | 10 | 16 | 0.42 | 0.75 | 3.25 (0.25, 14.25) | 53 | 65 | 0.39 | 0.74 | 3.25 (0.25, 16.25) |
| median LPS | −0.03 | 8 | 16 | 0.33 | 0.80 | 3.25 (0.25, 5.25) | 43 | 65 | 0.32 | 0.79 | 3.25 (0.25, 8.25) |
| lowest p-value | 2.56 | 2 | 16 | 0.08 | 0.95 | 0.25 (0.25, 1.25) | 9 | 65 | 0.07 | 0.96 | 0.25 (0.25, 1.25) |
| 85th percentile | 3.06 | 2 | 15 | 0.08 | 0.93 | 0.25 (0.25, 1.25) | 9 | 61 | 0.07 | 0.94 | 0.25 (0.25, 1.25) |
| 95th percentile | 4.31 | 0 | 6 | 0.00 | 0.75 | 0.25 (0.25, 0.25) | 0 | 19 | 0.00 | 0.77 | 0.25 (0.25, 0.25) |

Note: FP, false positives; n, number of animals in the group; TP, true positives; FPR, false-positive rate; Acc., accuracy; FWLT, first-warning lead time (for TP only); min = minimum; max = maximum.

### Multivariable evaluation by AS

To compare machine-learning variable selection by RSF to the Cox-PH-based LPS, the AS was built and evaluated. The RSF ranked body weight as the strongest predictor of survival (importance = 0.219), followed by distress score (0.166) and burrowing (0.070), while nesting and temperature (0.015 and 0.005) contributed almost nothing to prediction accuracy (Fig. 2). Thus, only the top three variables were used to build the AutoScore. From these variables, body weight (0, 30 or 40 points depending on 3 intervals) and the distress score (0, 10 or 40 points depending on 3 intervals) contributed most to this score, followed by burrowing (0, 10 or 20 points depending on 3 intervals; see table S3). Thus, the distress score and body weight contributed most to the score (for single observations, see table S4), similar to what has been observed when calculating the LPS (table S2).

**Fig. 2.**
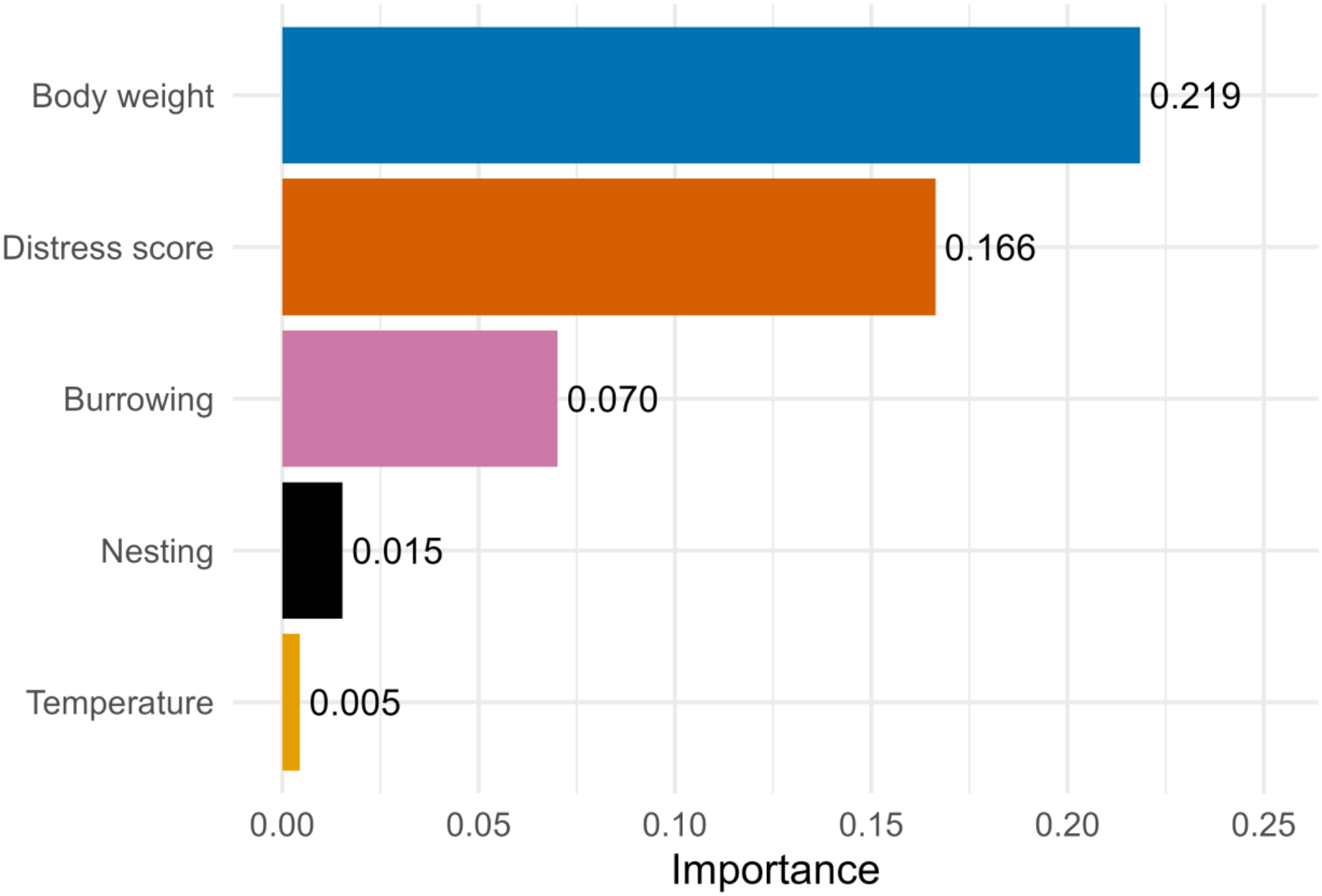
Random survival forest-based variable importance ranking. The bar chart shows variable importance scores ranked in descending order. Body weight ranked highest, followed by distress score, with burrowing ranked third. Nesting and temperature received lowest importance and were excluded from the final AutoScore calculation.

To see when before the outcome these three variables began to influence the RSF predictions, their SurvSHAP values (SurvSHAP(t): time-dependent, SHapley Additive exPlanations of survival-model predictions) were examined by lead time (Fig. 3). In non-survivors, burrowing and body weight began to lower predicted survival about 3.25 days before outcome, when their mean SurvSHAP values turned negative (−0.011 and −0.003, with 95% CIs including 0); body weight fell further to −0.13 at 0.25 days (Fig. 3A, B). The distress score stayed positive until 2.25 days, turned negative at 1.25 days (−0.09), then dropped sharply to −0.45 at 0.25 days (Fig. 3C), and its share of relative importance rose from ∼46–51% to 70% at 0.25 days (Fig. 3D).

**Fig. 3.**
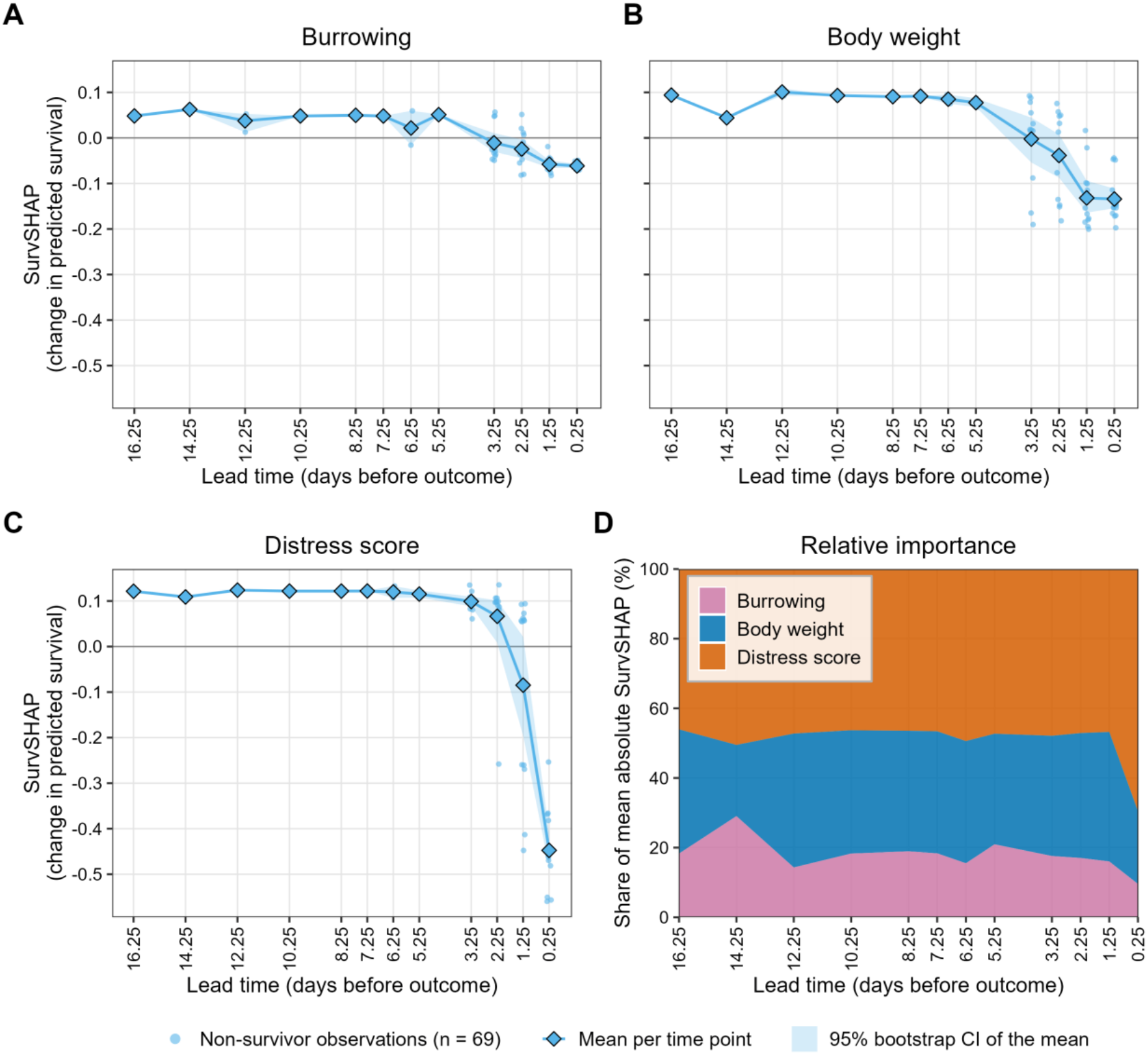
Contribution of burrowing, body weight and distress score to predicted survival over the next 1.25 days at each lead time (days before the outcome), and their relative importance. (A to C) Burrowing (A), body weight (B) and distress score (C): each point is one of the 69 non-survivor observations; its SurvSHAP value, from a random survival forest, is the variable’s contribution to the predicted probability of surviving the next 1.25 days, and negative values indicate lower predicted survival. Diamonds show the mean SurvSHAP per time point and the shaded band its 95% bootstrap confidence interval (2,000 resamples of animals). (D) Relative importance: each variable’s share (%) of the summed mean absolute SurvSHAP values at each lead time.

To assess the quality of the score assignment and ranking, the scoring scheme was applied to the test dataset (8 animals, 3 of them non-survivors; n = 25 observations, 10 from survivors and 15 from non-survivors). The AS in the test set was able to separate survivors and non-survivors with a C-index of 0.918 (95% CI 0.834–0.990). Because this test set was small, the AutoScore was also applied to the full dataset, where like LPS (fig. S2), it separated survivors from non-survivors well (fig. S4).

Similar to LPS, five cut-offs were compared to find the optimal balance between the FPR and FWLT. The values for the five cut-offs, J-optimal (AS = 30), median (40), lowest p (30), 85th percentile (70) and 95th percentile (100), were taken from the observations (fig. S5), and performance was then summarized per animal (Table 3). At the J-optimal cut-off (AS = 30), all 16 non-survivors were flagged as TP, with a median FWLT of 3.25 days (range 0.25–14.25, Table 3). This came at the cost of 12 false positives (FPR 0.50, accuracy 0.70). The median cut-off (AS = 40) also flagged all 16 non-survivors as TP with a median FWLT of 3.25 days (range 0.25–7.25), and it produced fewer false positives (FPR 0.38, accuracy 0.78). The lowest p cut-off coincided with the J-optimal cut-off (AS = 30). The 85th percentile cut-off (AS = 70) still flagged all 16 non-survivors, with five false positives (FPR 0.21, accuracy 0.88), and shortened the median FWLT to 1.25 days (range 0.25–3.25). The 95th percentile cut-off (AS = 100) produced no false positives (FPR 0.00, accuracy 0.88) but missed 5 non-survivors and shortened the median FWLT to 0.25 days (range 0.25–1.25). The digital-twin cohort gave a similar result as the original cohort: the median FWLT was identical at every cut-off, with a longer maximum at the J-optimal (16.25 vs 14.25 days) and the median cut-off (14.25 vs 7.25 days). The twin and original cohorts showed only minor differences in FPR and accuracy (Table 3).

**Table 3.** AutoScore (AS) risk stratification per animal at five AS cut-offs, in the original cohort and in the 200-animal digital-twin cohort.

|  |  | **Original cohort<br>(N = 40; 24 survivors, 16 non-survivors)** |  |  |  |  | **Digital-twin cohort<br>(N = 200; 135 survivors, 65 non-survivors)** |  |  |  |  |
| **Threshold** | **AS cut-offs** | **FP (n)** | **TP (n)** | **FPR** | **Acc.** | **median FWLT (min, max)** | **FP (n)** | **TP (n)** | **FPR** | **Acc.** | **median FWLT (min, max)** |
|---|---|---|---|---|---|---|---|---|---|---|---|
| J-optimal | 30 | 12 | 16 | 0.50 | 0.70 | 3.25 (0.25, 14.25) | 64 | 65 | 0.47 | 0.68 | 3.25 (0.25, 16.25) |
| median AS | 40 | 9 | 16 | 0.38 | 0.78 | 3.25 (0.25, 7.25) | 51 | 65 | 0.38 | 0.75 | 3.25 (0.25, 14.25) |
| lowest p-value | 30 | 12 | 16 | 0.50 | 0.70 | 3.25 (0.25, 14.25) | 64 | 65 | 0.47 | 0.68 | 3.25 (0.25, 16.25) |
| 85th percentile | 70 | 5 | 16 | 0.21 | 0.88 | 1.25 (0.25, 3.25) | 29 | 65 | 0.21 | 0.86 | 1.25 (0.25, 3.25) |
| 95th percentile | 100 | 0 | 11 | 0.00 | 0.88 | 0.25 (0.25, 1.25) | 0 | 39 | 0.00 | 0.87 | 0.25 (0.25, 1.25) |

Note: FP, false positives; n, number of animals in the group; TP, true positives; FPR, false-positive rate; Acc., accuracy; FWLT, first-warning lead time (for TP only); min = minimum; max = maximum.

## DISCUSSION

### Distress score and body weight are robust predictors across methods

Distress score and body weight emerged as robust, model-independent predictors of the humane endpoint in this PDA model (tables S2-S4). Interestingly, two independent lines of inquiry, Harris et al. [22], studying an infectious-disease model and Helgers et al. [10], studying a rat glioma model, converged on the same two variables. This suggests that both, a clinical distress score and body weight belong in a monitoring framework for early humane endpoints, irrespective of disease context. However, the two variables do not carry the same information over time: SurvSHAP showed that body weight and burrowing signal deterioration about 3 days before death, whereas the distress score mainly marks imminent death. Combining such early and late indicators may therefore give earlier warning of a humane endpoint without losing specificity.

Both the LPS and the AS discriminated comparably (C-index 0.93 and 0.92 respectively) and performed similarly per animal at the J-optimal and median cut-offs (Tables 2 and 3). This is likely because both scores weight the variables by Cox log-HR, the LPS uses coefficients on each variable’s deviation from its mean, and the AS as integer points for three binned variables, with the RSF serving only to select and rank variables. The key advantage of AS is that it can be readily calculated at the cage side, whereas the LPS requires computation based on the regression coefficients (β). This makes AS a more practical and user-friendly approach for implementation in future projects.

### Digital-twin analysis reveals differential prognostic potential of variables

The digital-twin replicates indicated that the three non-significant variables, burrowing, nesting and temperature, are not equivalent. Burrowing had a moderate effect that reached significance reliably in the 200-animal twin cohort (table S1), whereas nesting and temperature had small effects and did not reach 80% power at any cohort size tested (Fig. 1). This suggests that burrowing carries prognostic information. Indeed, several publications have suggested that burrowing activity may contribute to early humane endpoint detection. For example, in murine pancreatic cancer models, Brandstetter et al. [23] found burrowing to be a robust predictor of the humane endpoint, and burrowing is generally a sensitive indicator of impaired well-being in mice [7, 8], declining progressively, for example, in dextran sulfate sodium (DSS) colitis [7].

Nesting is an established welfare indicator [8], and body temperature has also been used as a humane endpoint, with hypothermia for example, predicting mortality in murine sepsis [24]. However, despite their value in assessing animal welfare, these indicators may be appropriate only in specific disease contexts.

### Digital twins and RSF as a reduction strategy

From the 3Rs perspective [3], confirming the effect of a variable such as burrowing in vivo would require substantially more animals (here roughly 160 additional mice). Our results show that this question can instead be addressed from existing data without using additional animals. Digital-twin replication showed that burrowing had a moderate effect that would reach significance in a larger cohort, whereas nesting and temperature had small effects (Fig. 1). Interestingly, the RSF independently identified burrowing as a predictor using data solely from the original 40 animals (Fig. 2), in line with the finding from the digital-twin cohorts. Thus, the signal for burrowing being informative was already present in the original data, rather than being an artifact of the twin-generation procedure. This suggests that methods such as RSF can capture contributions of variables whose effects do not reach significance with conventional significance testing in small cohorts. This indicates that digital twins, when combined with efficient analytical methods such as the RSF, offer a means of refining humane endpoints without increasing animal use.

### Threshold choice: lead time versus false positives

Whichever score is used, a cut-off must still be chosen, and accuracy, the conventional metric, cannot settle that choice because it treats all errors equivalently. For example, in Table 2 the LPS accuracy was 0.75 both with 10 false positives at the J-optimal cut-off and with 10 missed humane endpoints at the 95th percentile cut-off. However, these errors carry very different consequences. A missed endpoint prolongs suffering, whereas a false positive removes a would-be survivor from the experiment. Removing a would-be survivor reduces statistical power or requires replacement with an additional animal, causing additional suffering and requiring more animals [3]. Thus, from the reduction perspective [3], we weight false positives more heavily and favor a cut-off that keeps the FPR low, while still detecting most TPs (non-survivors). However, this comes at the cost of warning lead time: the stricter cut-offs (e.g., the 95th percentile) push the FPR toward zero only by delaying the warning until disease is already severe, shortening the median FWLT to 0.25 days and missing 10 (LPS) or 5 (AS) non-survivors (Tables 2 and 3). The 85th percentile cut-off of the AS (AS = 70) lay between these extremes (Table 3): it still flagged all 16 non-survivors, with fewer false positives than the median cut-off (5 vs 9; FPR 0.21 vs 0.38), at a median FWLT of 1.25 days (range 0.25–3.25), and the digital-twin cohort showed the same pattern. The 85th percentile cut-off of the LPS (LPS = 3.06), by contrast, missed one non-survivor and gave a median FWLT of 0.25 days (Table 2). Such stricter cut-offs may therefore be useful only for protocols in which avoiding premature endpoints takes priority over early warning, or as a confirmatory criterion when deciding whether an individual animal has reached its humane endpoint.

The J-optimal and median cut-offs yield a median FWLT of 3.25 days, suggesting that these cut-offs could reduce animal suffering over a substantial period. This FWLT represents a practical window in which to intensify care and/or confirm the necessity of euthanizing an animal. Their main disadvantage, however, is a relatively high FPR, which means they should not be used as the sole basis for an immediate euthanasia decision. Instead, crossing these cut-offs for the first time is best interpreted as a trigger for intensifying monitoring, or improving medical care, with euthanasia decided only after two or more consecutive warnings. These considerations also highlight a broader methodological point: studies developing early humane endpoints should routinely report FWLT alongside FPR and true-positive rate (TPR). FPR and TPR describe which errors a score makes, but lead time determines how many days or hours of suffering can actually be reduced by an early humane endpoint.

No single cut-off optimizes accuracy, FPR and lead time at once. We therefore recommend that future humane-endpoint studies use complementary multivariable approaches and (i) report TPR and FPR across several thresholds rather than a single ‘optimal’ cut-off; (ii) quantify the FWLT at each reported threshold; (iii) express the false-positive burden as the number of replacement animals it implies; (iv) use a sample-size sensitivity analysis (e.g., digital-twin simulation), or an equivalent replication approach to estimate the cohort size non-significant variables would need to reach significance; (v) treat the sensitivity-specificity trade-off as an ethical choice without a universally correct answer.

### Limitations

This study has several limitations. First, because digital twins are derived from a fitted model, they cannot create biological information absent from the original data. Second, the cohort was small (40 mice, 16 non-survivors) and came from a single tumor model and facility, so the scores and cut-offs need external validation. Third, only male mice were analyzed, so the findings may not apply to females. Fourth, cut-offs were selected and assessed in the same cohort, which may overestimate their performance. Although these limitations call for external validation of the scores and cut-offs, they are unlikely to alter the qualitative conclusions that warning thresholds involve a trade-off between false positives and lead time, and that the RSF identified burrowing as an additional predictor from the original 40 animals alone, independently of the digital twins.

## MATERIALS AND METHODS

### Ethics statement

All animal experiments were approved by the German local authority, the Landesamt für Landwirtschaft, Lebensmittelsicherheit und Fischerei Mecklenburg-Vorpommern (approval no. 1-016/21, dated 12 April 2021), were conducted in compliance with ethical guidelines and national law, and followed the ARRIVE guidelines and EU Directive 2010/63/EU on the protection of animals used for scientific purposes.

### Animals, disease model and longitudinal welfare data collection

A syngeneic PDA model characterized by lung metastasis was established in male C57BL/6J mice by injection of 6606PDA cells into the pancreas and the tail vein, as described previously [19, 20]. Only male mice were used because too few females reached the humane endpoint [19]. Animal welfare indicators such as burrowing activity, body weight, a distress score, nesting behavior, and body temperature were recorded at the middle (day 18) and late (day 35) phases of tumor growth. From day 18 onward, all five variables were assessed daily in any mouse that had lost ≥10% of its baseline body weight. Body weight and burrowing were expressed as the percentage change from each animal’s own tumor cell pre-implantation baseline, calculated as (current − baseline) / baseline × 100. Thus, negative values indicate a decrease relative to baseline. Observations (one welfare assessment of a single mouse on a given day, recording all welfare variables), from postoperative days 1–3 were excluded to avoid misinterpreting surgery-related distress as disease-related deterioration. In addition, only observations with complete measurements for all five variables were included in the analysis. The final dataset comprised 40 mice (24 survivors, 60%; 16 non-survivors, 40%) with a total of 117 observations (Data S1).

### Statistical analysis

#### Multivariable Cox-PH model

Multivariable Cox-PH regression and subsequent analyses were implemented using the survival package for R (version 4.5.2) [21, 25]. The proportional hazards (PH) assumption was checked for each covariate with cox.zph, based on scaled Schoenfeld residuals [26, 27], and discrimination was summarized by Harrell’s concordance index (C-index) [28]. Effects are reported as regression coefficients (β) and hazard ratios (HR) with 95% confidence intervals (CI); HR > 1 denotes an increased hazard and HR < 1 a decreased hazard. The percentage change in hazard per one-unit increase in a covariate was obtained as (HR − 1) × 100, and the corresponding change per one-unit decrease in the reciprocal hazard ratio was obtained as (1/HR − 1) × 100 [21]. Statistical precision of each β was assessed by its standard error (SE), clustered by animal [29].

The SE estimates how much β would vary between independent cohorts of the same size, with a smaller SE indicating a more precise estimate. All comparisons with p < 0.05 were considered significant.

#### Digital-twin replication cohorts

As a sample-size sensitivity analysis, digital-twin cohorts of 12 sizes (N = 50–2000) were generated by an extended Monte Carlo simulation in three steps. First, a real mouse was selected at random, and its five variable values from its last observation (time 0.25 days, i.e. on the day of its outcome) were assigned to the synthetic animal [30]. These values served only to set the synthetic animal’s risk (its Cox-PH LPS). A time to event was then drawn at random from the survival curve that the fitted Cox-PH model predicts for this risk [16]. If the simulated time exceeded the longest follow-up in the real cohort (17.25 days), the animal was classified as a survivor. Because the outcomes are drawn from the model’s predicted risk rather than copied, the ratio of survivors and non-survivors varies between replicate cohorts. Second, each synthetic animal received the complete observation sequence of one real mouse with the same outcome (survivor or non-survivor). This donor mouse was chosen at random, with mice whose follow-up was closest in length to the simulated time to event more likely to be selected (hot-deck donor matching, i.e. filling a synthetic record with the observed data of a similar real animal [31]). All observations of a synthetic animal therefore come from one real mouse, in their original order. This preserves the mouse’s trajectory and the dependence between its repeated observations. Third, these observations were aligned to the real daily assessment schedule, with the last one placed on the day of the simulated outcome (time 0.25 days). Each observation was then assigned its time to event, i.e. the number of days remaining until the simulated outcome plus 0.25, as in the real cohort. The mouse whose values determined the simulated risk could therefore differ from the mouse that provided the observation sequence.

Since a single twin cohort represents only one possible outcome, the twin-generation procedure was repeated across all 12 cohort sizes with 200 replicate cohorts per size. A multivariable Cox-PH model with SE clustered by animal was fitted to each replicate, and p-values were calculated to assess reproducibility of results. Statistical power of variables at each cohort size was estimated as the percentage of replicates yielding a significant result (p < 0.05). A cohort size of N = 200 was then used for comparison with the original data, because it was the smallest size tested at which one of the three variables that were non-significant in the original data crossed the significance threshold of <0.05 in >80% of the replicates. Agreement between real and twin cohorts in means, standard deviations, and pairwise correlations was quantified by linear regression, as proposed by Fisher et al. [17].

#### Linear predictor score

The LPS was calculated as previously published [13] with the predict function (type = “lp”) of the survival package in R [21, 25]. For each observation i, the deviation of each variable from its mean was multiplied by its Cox coefficient (β, log hazard ratio), and the five products were summed: 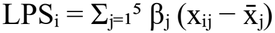. Where i: one observation (the formula is applied to every observation point), j: one of the five variables, x_ij_: the value of variable j measured at observation i, 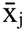: the mean of variable j over all observations in the cohort. β_j_: the Cox coefficient for variable j, and 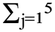 is the sum of the five terms. Because the LPS is additive, it splits exactly into per-variable contributions, which were used to identify the variable dominating each observation.

#### AutoScore (AS)

To develop a practical and interpretable risk assessment tool, an integer-based scoring system was constructed as previously published [14] with the AutoScore-Survival functions of the AutoScore package in R [25, 32]. The 40 animals were split randomly 70:10:20, stratified by outcome, into training (28 animals, n = 81 observations), validation (4 animals, n = 11) and test (8 animals, n = 25) sets, so that all observations of an animal were in the same set. First, to ensure only the most predictive features were included in the model, an RSF was fitted to rank and select variables based on their importance [14]; each of its 1,000 trees was grown on a bootstrap sample of whole training animals. Breakpoints (or interval limits) were determined for each of the three most important variables by k-means clustering (three bins per variable). Each bin was assigned integer points proportional to its log hazard ratio from a Cox-PH model fitted to the binned observations of the training set, with 0 points for the lowest-risk bin. Points were scaled so that the maximum possible total score was 100. The scoring scheme was then applied to all 117 observations. The 95% CI of the test-set C-index was obtained by resampling the test animals (2,000 bootstrap samples).

We explained the RSF predictions with SurvSHAP(t), using the survex R package [33, 34]. For each observation SurvSHAP(t) gives the change in predicted survival probability that each variable causes. Values are reported for survival up to the next daily observation (1.25 days) and plotted against lead time. Relative importance was each variable’s share (%) of the total mean absolute SurvSHAP at each lead time. For this analysis the RSF was fitted to all 117 observations, with each of its 1,000 trees grown on a bootstrap sample of whole animals, and the 95% CIs of the mean SurvSHAP values were obtained by resampling animals (2,000 bootstrap samples).

#### Threshold selection

The pROC package [35] was used to assess the ability of the LPS and AS thresholds to correctly classify outcomes. Every observable value (i.e., all observations) for either score was treated as candidate cut-offs, and for each we calculated sensitivity, specificity, Youden’s index (J) and log-rank p-value [36–38]. Because the diagnostic quality of the risk score depends heavily on threshold selection, we evaluated five distinct cut-offs to capture different application strategies for optimal statistical balance (maximizing J = J-optimal), the maximum divergence in survival (minimizing the log-rank p-value = lowest p), the population midpoint (median), and strict high-risk criteria (85th and 95th percentiles). We set the cut-off per observation rather than per animal, as both the LPS and AS are calculated from the values recorded at a single observation. This also matches how the scores are used in practice, where an animal is flagged at the specific observation that its score crosses the cut-off. Furthermore, the LPS is calculated using Cox-PH coefficients estimated per observation (SE clustered by animal), whereas the standard log-rank test assumes that observations are independent. However, to maintain practical relevance, final performance metrics for each cut-off are reported per animal.

Using these cut-offs based on observed points, animals were classified as high risk (≥ cut-off) or low risk (< cut-off). These risk groups were further categorized as true positives (TP, high risk in non-survivors), false positives (FP, high risk in survivors), true negatives (TN, low risk in survivors) and false negatives (FN, low risk in non-survivors). From these, sensitivity (Se = TP/(TP + FN)), specificity (Sp = TN/(TN + FP)), false-positive rate (FPR = FP/(FP + TN), equivalently 1 − specificity), accuracy (Acc. = (TP + TN)/(TP + FP + FN + TN)) and J (= Se + Sp − 1) were computed. Median first-warning lead time (FWLT) was calculated as the number of days between the first flagged high-risk observation and the actual endpoint, across all non-survivors (TP only).

## DATA AVAILABILITY

All data and code needed to evaluate and reproduce the results in this study are provided as Data S1 and are publicly available at Zenodo (https://doi.org/10.5281/zenodo.25239372).

## Funding

This work was supported by the Deutsche Forschungsgemeinschaft (DFG), FOR2591, grants TA 2072/1-1, VO 450/15-2, VO 450/15-3, ZE 712/1-2, and ZE 712/1-3.

## Author contributions

Conceptualization: B.V., D.Z., M.I.K., X.Z.

Funding acquisition: B.V., D.Z., S.R.T.

Investigation: B.S., D.Z.

Data curation: B.S., D.Z., M.I.K.

Formal analysis: B.V., D.Z., M.I.K.

Writing-original draft: B.S., D.Z., M.I.K.

Writing-review & editing: B.S., B.V., D.Z., M.I.K., S.R.T., X.Z.

## Competing interests

The authors declare that they have no competing interests.

## Use of artificial intelligence

During the preparation of this work the authors used Claude (Sonnet 5 and Opus 5.5) in order to refine syntax and improve language and as a coding assistant for the analysis scripts. The authors specified all analyses, reviewed and validated all code and results, and take full responsibility for the content of the publication.

## SUPPLEMENTARY MATERIALS

**The Supplementary Materials include:**

Figs. S1 to S5 Tables S1 to S4

**Other Supplementary Materials for this manuscript, not included in the Supplementary Materials file, include the following:**

Data S1 (analysis code and data; available at Zenodo, https://doi.org/10.5281/zenodo.25239372)

## Notes

https://doi.org/10.5281/zenodo.25239372

### Competing Interest Statement

The authors have declared no competing interest.

