## Supplementary Materials Figs. S1- S5 & Tables S1-S4 for "Multivariable Risk Scores and Digital-Twin Cohorts for Animal Welfare"


Muhammad Imran Khan *et al.*

*Corresponding author. Email: MuhammadImran.Khan@med.uni-rostock.de


**The Supplementary Materials include:**

Figs. S1 to S5
Tables S1 to S4

**Other Supplementary Materials for this manuscript, not included in this file, include the following:**

Data S1 (analysis code and data; available at Zenodo, https://doi.org/10.5281/zenodo.25239372)

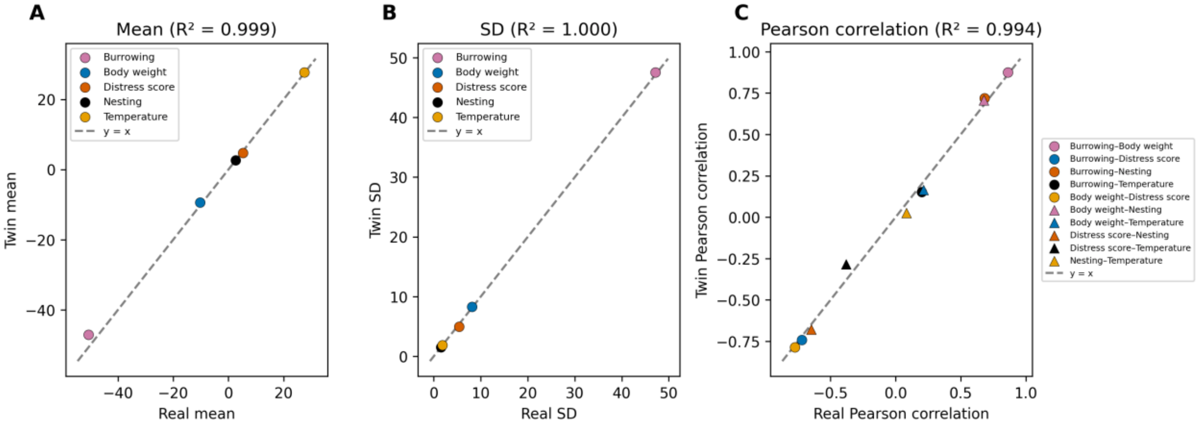


**Fig. S1.**

**Agreement of statistical features between the real and N = 200 digital-twin cohort.** Each point is one welfare variable (A: mean, B: SD) or one pair of welfare variables (C: Pearson correlation), plotted as the twin value against the real value; the dashed line is y = x. $R^2$ is a measure of agreement (its value comes from a linear regression of the twin values on the real values in each panel).

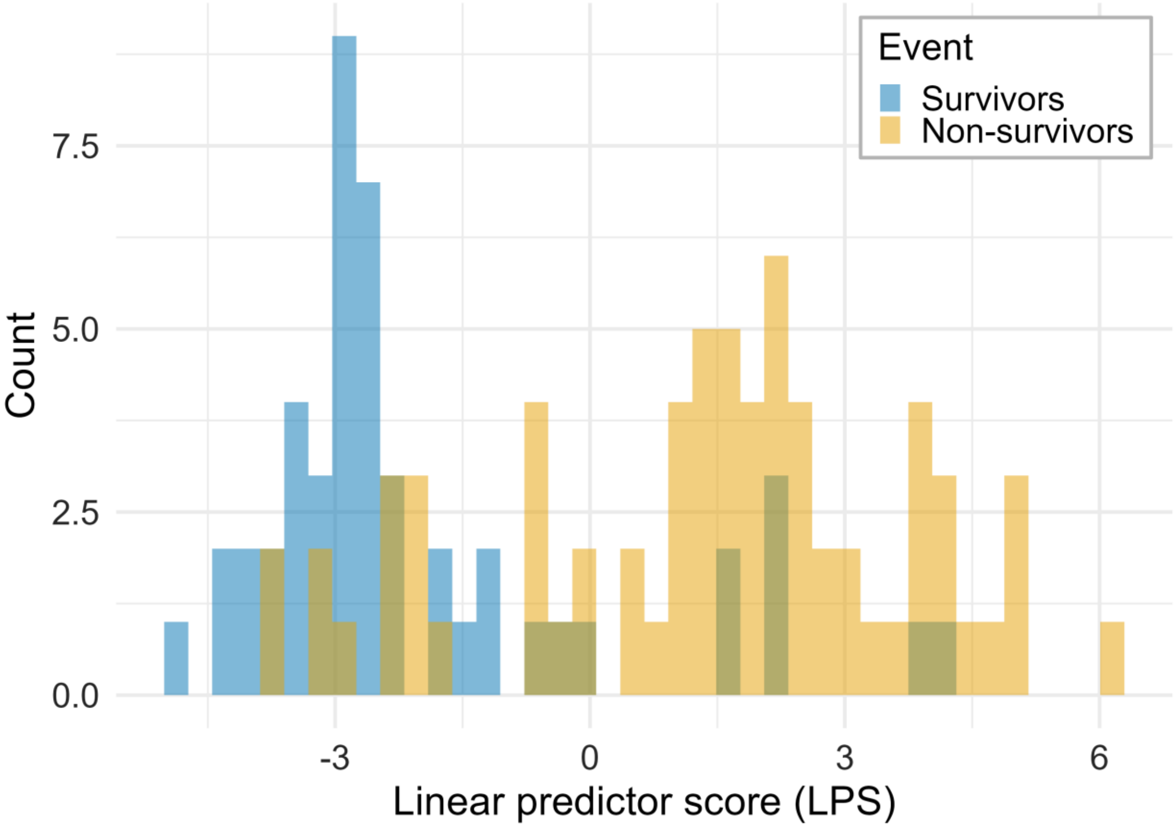


**Fig. S2.**

**Distribution of linear predictor score (LPS) stratified by outcome: non-survivors (orange) and survivors (blue).** The shift of the LPS distribution toward higher values in observations of non-survivors reflects the prognostic signal captured by the LPS.

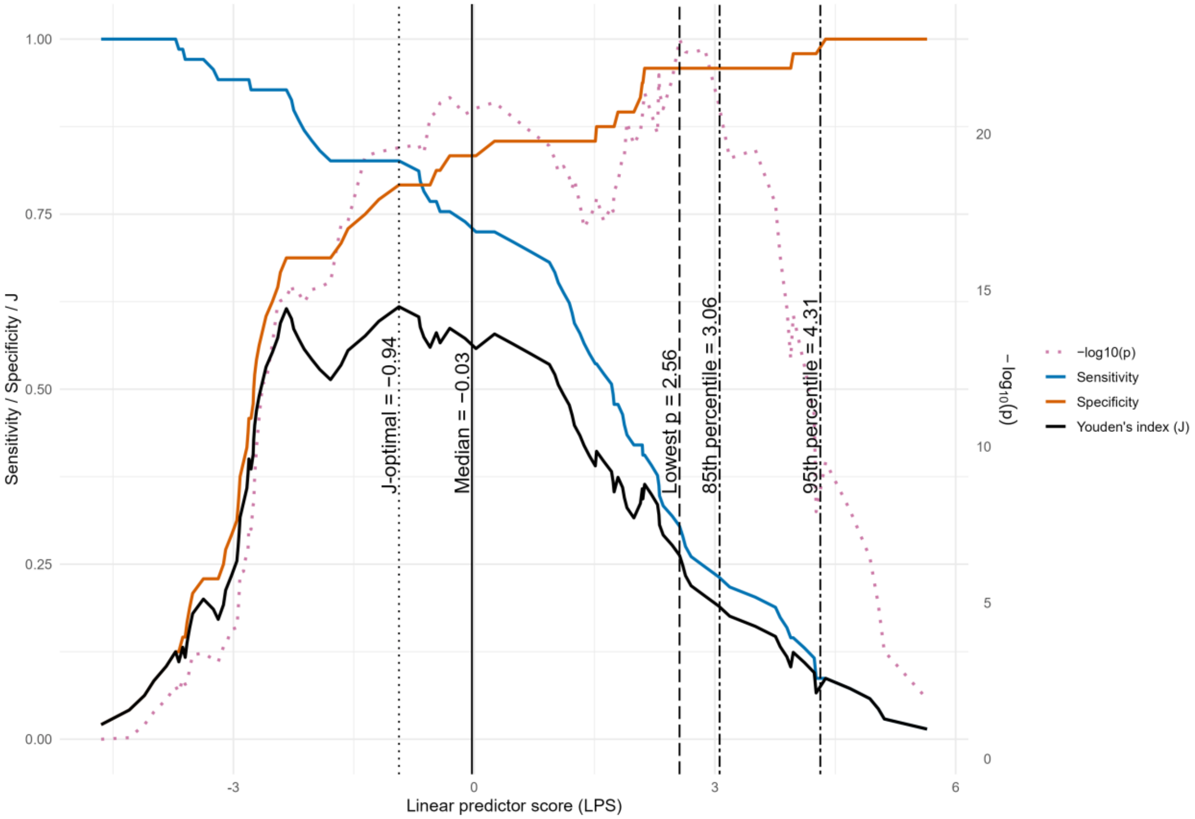


**Fig. S3.**

**Selection of linear predictor score (LPS) cut-offs.** Sensitivity, specificity, Youden's index (J) and $-\log_{10}$ of the log-rank p-value at every observed LPS value (N = 117 observations of the original animal cohort), with the five cut-offs chosen for comparative assessment are presented. Note: J-optimal (−0.94) = the LPS with the highest J; median (−0.03) = the median LPS of all observations; lowest p (2.56) = the LPS with the smallest log-rank p-value, i.e. the strongest survival separation; 85th and 95th percentiles (3.06 and 4.31) = the LPS values exceeded by 15% and 5% of observations; $-\log_{10}(p)$ = negative base-10 logarithm of the log-rank p-value at each cut-off (rescaled to the 0–1 axis; unscaled values on the right axis).

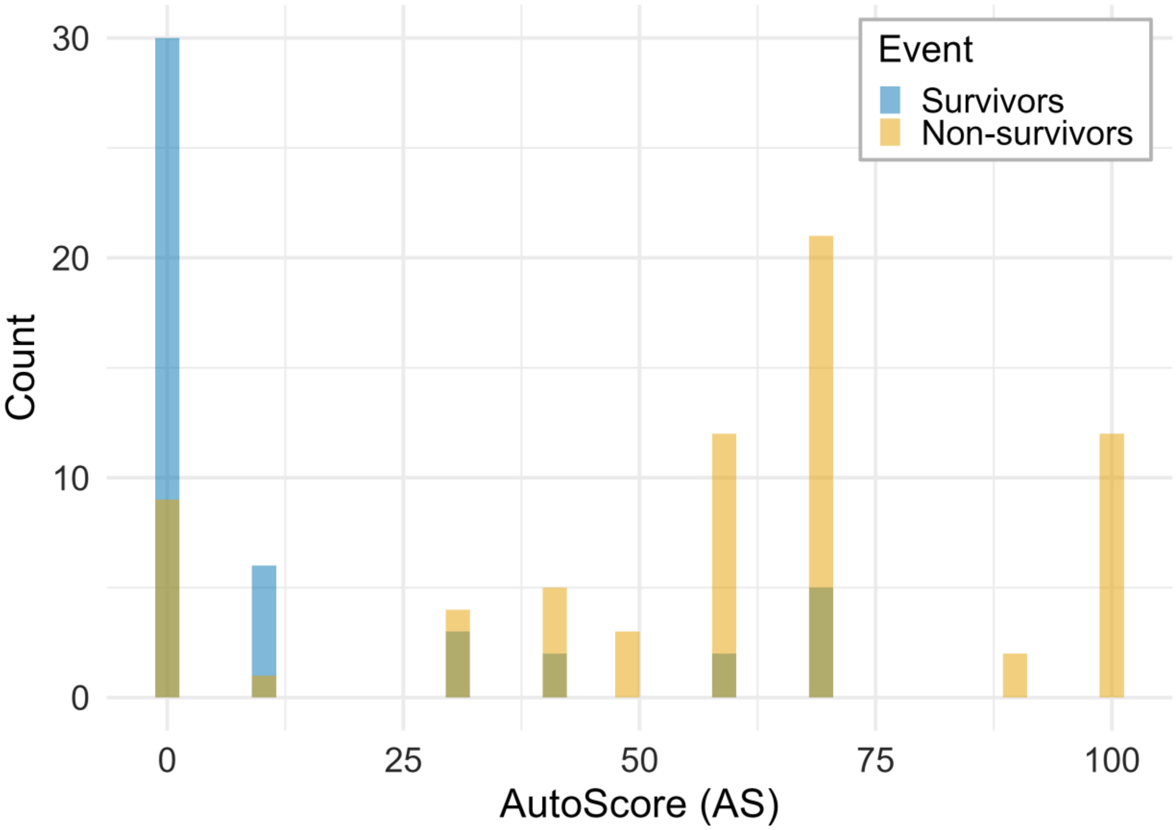


**Fig. S4.**

**Distribution of AutoScore (AS) stratified by outcome: survivors (blue) and non-survivors (orange).** The shift of the AS distribution toward higher values in observations of non-survivors reflects the prognostic signal captured by the AS.

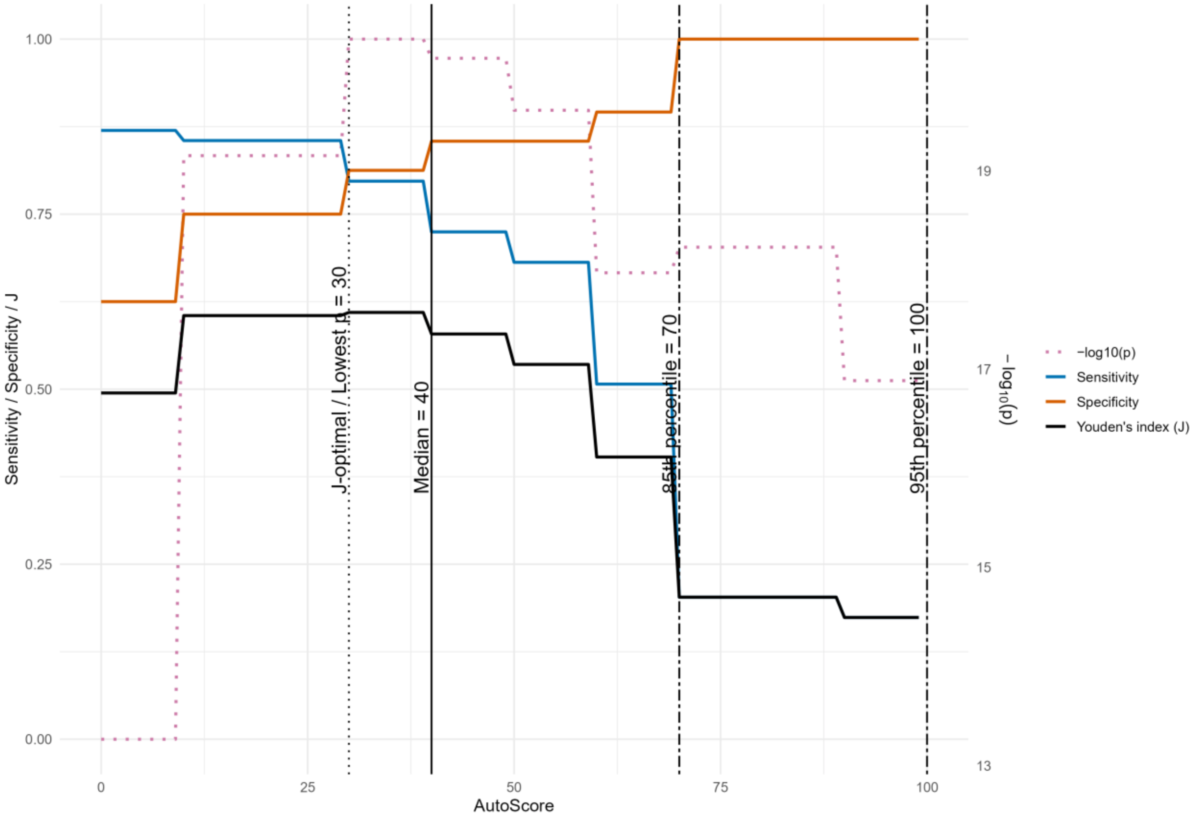


**Fig. S5.**

**Selection of AutoScore (AS) cut-offs.** Sensitivity, specificity, Youden's index (J) and $-\log_{10}$ of the log-rank p-value at every observed AS value (N = 117 observations of the original animal cohort), with the five cut-offs chosen for comparative assessment are presented. Note: J-optimal (30) = the AS with the highest J; median (40) = the median AS of all observations; lowest p (30) = the AS with the smallest log-rank p-value, i.e. the strongest survival separation (it coincides with the J-optimal cut-off and shares its line); 85th and 95th percentiles (70 and 100) = the AS values exceeded by 15% and 5% of observations; $-\log_{10}(p)$, negative base-10 logarithm of the log-rank p-value at each cut-off, rescaled to the 0–1 axis; unscaled values on the right axis.

### Table S1.

**Multivariable Cox-PH model in digital-twin cohort (N = 200 mice, 555 observations).** C-index = 0.930.

| Variable | β | HR (95% CI) | p-value | significance | % change in hazard per +1 unit |
|---|---|---|---|---|---|
| Burrowing | −0.01 | 0.99 (0.98–1.00) | <0.001 | *** | −1% |
| Body weight | −0.15 | 0.86 (0.83–0.90) | <0.001 | *** | −14% |
| Distress score | +0.25 | 1.28 (1.23–1.33) | <0.001 | *** | +28% |
| Nesting | −0.03 | 0.97 (0.84–1.11) | 0.65 | ns | −3% |
| Temperature | −0.01 | 0.99 (0.94–1.04) | 0.75 | ns | −1% |

Note: $\beta$, regression coefficient; HR, hazard ratio; CI, confidence interval; ns, not significant; ***, $p < 0.001$; %, percentage change in hazard per unit increase.

### Table S2.

**Linear predictor score (LPS) calculation for original data, showing how much each variable contributes to the total score.**

| id | event | time | Body weight | Distress score | Burrowing | Nesting | Temperature | Body weight points | Distress score points | Burrowing points | Nesting points | Temperature points | LPS |
|---|---|---|---|---|---|---|---|---|---|---|---|---|---|
| BS108b | 1 | 0.25 | −22.37 | 14 | −100.00 | 1 | 25.37 | 1.99 | 1.88 | 0.55 | −0.01 | 0.08 | 4.49 |
| BS108b | 1 | 1.25 | −17.43 | 9 | −99.50 | 1 | 25.63 | 1.18 | 0.80 | 0.54 | −0.01 | 0.07 | 2.59 |
| BS108b | 1 | 2.25 | −13.16 | 7 | −62.00 | 4 | 27.43 | 0.48 | 0.37 | 0.13 | 0.01 | 0.00 | 0.98 |
| BS108b | 1 | 3.25 | −10.20 | 4 | −22.00 | 3 | 28.90 | −0.01 | −0.28 | −0.32 | 0.00 | −0.05 | −0.66 |
| BS108b | 1 | 8.25 | −6.25 | 2 | 0.00 | 4 | 26.70 | −0.65 | −0.72 | −0.57 | 0.01 | 0.03 | −1.89 |
| BS109 | 0 | 0.25 | −3.78 | 0 | −30.00 | 4 | 26.70 | −1.06 | −1.15 | −0.23 | 0.01 | 0.03 | −2.39 |
| BS109 | 0 | 17.25 | 0.00 | 0 | −24.00 | 4 | 26.87 | −1.67 | −1.15 | −0.30 | 0.01 | 0.03 | −3.09 |
| BS110 | 0 | 0.25 | −17.26 | 7 | −65.82 | 2 | 25.83 | 1.15 | 0.37 | 0.17 | 0.00 | 0.07 | 1.75 |
| BS110 | 0 | 17.25 | −6.51 | 2 | −17.35 | 2 | 27.20 | −0.61 | −0.72 | −0.37 | 0.00 | 0.01 | −1.69 |
| BS111 | 0 | 0.25 | −24.41 | 12 | −93.00 | 1 | 26.50 | 2.32 | 1.45 | 0.47 | −0.01 | 0.04 | 4.27 |
| BS111 | 0 | 17.25 | 0.68 | 2 | −9.00 | 4 | 26.73 | −1.79 | −0.72 | −0.47 | 0.01 | 0.03 | −2.93 |
| BS112 | 0 | 0.25 | −17.12 | 7 | −96.50 | 1 | 26.00 | 1.13 | 0.37 | 0.51 | −0.01 | 0.06 | 2.05 |
| BS112 | 0 | 17.25 | −0.34 | 2 | −2.00 | 4 | 26.83 | −1.62 | −0.72 | −0.54 | 0.01 | 0.03 | −2.84 |
| BS113 | 1 | 0.25 | −20.81 | 9 | −94.74 | 1 | 27.97 | 1.73 | 0.80 | 0.49 | −0.01 | −0.02 | 2.99 |
| BS113 | 1 | 1.25 | −16.77 | 4 | −92.76 | 3 | 27.33 | 1.07 | −0.28 | 0.47 | 0.00 | 0.01 | 1.27 |
| BS113 | 1 | 2.25 | −18.01 | 2 | −95.39 | 5 | 28.70 | 1.27 | −0.72 | 0.50 | 0.02 | −0.04 | 1.03 |
| BS113 | 1 | 3.25 | −19.25 | 4 | −95.39 | 2 | 27.20 | 1.48 | −0.28 | 0.50 | 0.00 | 0.01 | 1.70 |
| BS113 | 1 | 5.25 | −11.18 | 4 | −58.55 | 1 | 26.93 | 0.16 | −0.28 | 0.09 | −0.01 | 0.02 | −0.03 |
| BS114 | 0 | 0.25 | −5.98 | 2 | −66.90 | 4 | 26.97 | −0.70 | −0.72 | 0.18 | 0.01 | 0.02 | −1.20 |
| BS114 | 0 | 17.25 | 0.00 | 2 | 18.62 | 4 | 27.17 | −1.67 | −0.72 | −0.77 | 0.01 | 0.01 | −3.14 |
| BS133 | 1 | 0.25 | −20.75 | 12 | −95.96 | 1 | 24.77 | 1.72 | 1.45 | 0.51 | −0.01 | 0.11 | 3.77 |
| BS133 | 1 | 7.25 | −0.38 | 0 | 1.01 | 4 | 25.77 | −1.61 | −1.15 | −0.58 | 0.01 | 0.07 | −3.26 |
| BS136 | 0 | 0.25 | −1.07 | 0 | −5.73 | 5 | 26.83 | −1.50 | −1.15 | −0.50 | 0.02 | 0.03 | −3.11 |
| BS136 | 0 | 17.25 | −2.14 | 0 | −16.15 | 4 | 26.60 | −1.32 | −1.15 | −0.39 | 0.01 | 0.04 | −2.81 |
| BS137 | 1 | 0.25 | −17.41 | 25 | −100.00 | 1 | 23.00 | 1.17 | 4.26 | 0.55 | −0.01 | 0.17 | 6.15 |
| BS137 | 1 | 1.25 | −14.07 | 7 | −79.19 | 1 | 25.80 | 0.63 | 0.37 | 0.32 | −0.01 | 0.07 | 1.37 |

| id | event | time | Body weight | Distress score | Burrowing | Nesting | Temperature | Body weight points | Distress score points | Burrowing points | Nesting points | Temperature points | LPS |
|---|---|---|---|---|---|---|---|---|---|---|---|---|---|
| BS137 | 1 | 2.25 | −11.11 | 7 | −78.68 | 6 | 26.33 | 0.14 | 0.37 | 0.31 | 0.02 | 0.05 | 0.89 |
| BS137 | 1 | 3.25 | −13.33 | 7 | −87.82 | 5 | 25.77 | 0.51 | 0.37 | 0.41 | 0.02 | 0.07 | 1.37 |
| BS137 | 1 | 7.25 | −5.56 | 0 | −18.78 | 5 | 26.90 | −0.77 | −1.15 | −0.36 | 0.02 | 0.02 | −2.23 |
| BS139 | 0 | 0.25 | −4.01 | 0 | −4.02 | 6 | 26.27 | −1.02 | −1.15 | −0.52 | 0.02 | 0.05 | −2.62 |
| BS139 | 0 | 17.25 | 3.65 | 0 | 0.50 | 4 | 26.40 | −2.27 | −1.15 | −0.57 | 0.01 | 0.04 | −3.94 |
| BS140 | 0 | 0.25 | −12.41 | 8 | −98.34 | 3 | 26.33 | 0.36 | 0.58 | 0.53 | 0.00 | 0.05 | 1.52 |
| BS140 | 0 | 17.25 | −0.35 | 2 | 9.39 | 5 | 26.63 | −1.62 | −0.72 | −0.67 | 0.02 | 0.03 | −2.95 |
| BS141 | 0 | 0.25 | −16.13 | 8 | −96.00 | 2 | 26.10 | 0.97 | 0.58 | 0.51 | 0.00 | 0.06 | 2.10 |
| BS141 | 0 | 17.25 | −3.94 | 0 | 0.00 | 4 | 26.70 | −1.03 | −1.15 | −0.57 | 0.01 | 0.03 | −2.70 |
| BS142 | 1 | 0.25 | −20.16 | 18 | −100.00 | 1 | 25.53 | 1.62 | 2.75 | 0.55 | −0.01 | 0.08 | 4.99 |
| BS142 | 1 | 3.25 | −5.14 | 2 | 7.06 | 4 | 26.40 | −0.83 | −0.72 | −0.64 | 0.01 | 0.04 | −2.14 |
| BS144 | 1 | 0.25 | −20.38 | 18 | −99.26 | 1 | 23.77 | 1.66 | 2.75 | 0.54 | −0.01 | 0.14 | 5.08 |
| BS144 | 1 | 1.25 | −19.62 | 7 | −97.79 | 1 | 22.37 | 1.54 | 0.37 | 0.53 | −0.01 | 0.20 | 2.62 |
| BS144 | 1 | 2.25 | −16.54 | 7 | −81.62 | 1 | 24.17 | 1.03 | 0.37 | 0.35 | −0.01 | 0.13 | 1.86 |
| BS144 | 1 | 3.25 | −15.77 | 7 | −90.44 | 2 | 24.27 | 0.91 | 0.37 | 0.44 | 0.00 | 0.13 | 1.84 |
| BS144 | 1 | 10.25 | 1.15 | 0 | 8.09 | 4 | 26.20 | −1.86 | −1.15 | −0.66 | 0.01 | 0.05 | −3.61 |
| BS145 | 1 | 0.25 | −15.61 | 18 | −92.64 | 1 | 23.33 | 0.88 | 2.75 | 0.47 | −0.01 | 0.16 | 4.25 |
| BS145 | 1 | 1.25 | −17.28 | 13 | −86.50 | 1 | 25.93 | 1.15 | 1.66 | 0.40 | −0.01 | 0.06 | 3.27 |
| BS145 | 1 | 2.25 | −18.27 | 9 | −87.12 | 1 | 26.93 | 1.32 | 0.80 | 0.41 | −0.01 | 0.02 | 2.53 |
| BS145 | 1 | 3.25 | −15.95 | 7 | −98.16 | 3 | 26.30 | 0.94 | 0.37 | 0.53 | 0.00 | 0.05 | 1.88 |
| BS145 | 1 | 7.25 | −6.64 | 0 | −23.93 | 4 | 25.67 | −0.59 | −1.15 | −0.30 | 0.01 | 0.07 | −1.95 |
| BS146 | 1 | 0.25 | −21.28 | 18 | −94.83 | 1 | 24.90 | 1.81 | 2.75 | 0.49 | −0.01 | 0.10 | 5.14 |
| BS146 | 1 | 5.25 | −6.74 | 0 | 4.60 | 5 | 26.10 | −0.57 | −1.15 | −0.62 | 0.02 | 0.06 | −2.27 |
| BS164 | 1 | 0.25 | −21.46 | 14 | −100.00 | 1 | 27.67 | 1.84 | 1.88 | 0.55 | −0.01 | −0.01 | 4.25 |
| BS164 | 1 | 1.25 | −18.88 | 9 | −97.11 | 1 | 26.70 | 1.42 | 0.80 | 0.52 | −0.01 | 0.03 | 2.75 |
| BS164 | 1 | 2.25 | −12.45 | 5 | −62.43 | 3 | 27.37 | 0.36 | −0.07 | 0.13 | 0.00 | 0.01 | 0.44 |
| BS164 | 1 | 12.25 | 0.86 | 0 | 15.61 | 4 | 27.83 | −1.81 | −1.15 | −0.74 | 0.01 | −0.01 | −3.71 |
| BS165 | 0 | 0.25 | 0.00 | 0 | 93.98 | 4 | 27.43 | −1.67 | −1.15 | −1.61 | 0.01 | 0.00 | −4.42 |
| BS165 | 0 | 17.25 | −1.51 | 0 | −51.81 | 1 | 27.43 | −1.43 | −1.15 | 0.01 | −0.01 | 0.00 | −2.57 |
| BS166 | 0 | 0.25 | 0.35 | 2 | 53.60 | 5 | 27.50 | −1.73 | −0.72 | −1.16 | 0.02 | 0.00 | −3.59 |
| BS166 | 0 | 17.25 | −1.74 | 0 | 49.60 | 3 | 27.53 | −1.39 | −1.15 | −1.12 | 0.00 | 0.00 | −3.65 |
| BS167 | 0 | 0.25 | 5.15 | 2 | −29.00 | 1 | 27.53 | −2.52 | −0.72 | −0.24 | −0.01 | 0.00 | −3.49 |
| BS167 | 0 | 17.25 | 5.15 | 0 | −5.00 | 4 | 27.67 | −2.52 | −1.15 | −0.51 | 0.01 | −0.01 | −4.17 |
| BS168 | 0 | 0.25 | −5.56 | 5 | −79.79 | 3 | 27.50 | −0.77 | −0.07 | 0.32 | 0.00 | 0.00 | −0.50 |
| BS168 | 0 | 17.25 | 4.17 | 0 | −2.13 | 3 | 27.53 | −2.36 | −1.15 | −0.54 | 0.00 | 0.00 | −4.04 |
| BS169 | 0 | 0.25 | −1.56 | 0 | −19.00 | 4 | 27.40 | −1.42 | −1.15 | −0.35 | 0.01 | 0.01 | −2.91 |
| BS169 | 0 | 17.25 | 1.56 | 0 | −7.50 | 4 | 27.80 | −1.93 | −1.15 | −0.48 | 0.01 | −0.01 | −3.56 |
| BS51 | 0 | 0.25 | −22.81 | 12 | −95.74 | 1 | 28.77 | 2.06 | 1.45 | 0.50 | −0.01 | −0.05 | 3.95 |
| BS51 | 0 | 17.25 | −0.35 | 0 | 6.38 | 4 | 31.10 | −1.62 | −1.15 | −0.64 | 0.01 | −0.14 | −3.53 |
| BS52 | 1 | 0.25 | −22.46 | 12 | −100.00 | 1 | 31.00 | 2.00 | 1.45 | 0.55 | −0.01 | −0.13 | 3.86 |
| BS52 | 1 | 1.25 | −18.25 | 7 | −98.50 | 1 | 29.00 | 1.31 | 0.37 | 0.53 | −0.01 | −0.06 | 2.15 |
| BS52 | 1 | 2.25 | −11.23 | 4 | −56.00 | 2 | 31.03 | 0.16 | −0.28 | 0.06 | 0.00 | −0.13 | −0.20 |
| BS52 | 1 | 3.25 | −10.18 | 2 | −69.00 | 1 | 31.53 | −0.01 | −0.72 | 0.20 | −0.01 | −0.15 | −0.68 |
| BS52 | 1 | 12.25 | −4.21 | 0 | −62.50 | 3 | 30.00 | −0.99 | −1.15 | 0.13 | 0.00 | −0.09 | −2.09 |
| BS53 | 1 | 0.25 | −14.14 | 15 | −94.19 | 1 | 30.43 | 0.64 | 2.10 | 0.49 | −0.01 | −0.11 | 3.10 |
| BS53 | 1 | 1.25 | −17.59 | 7 | −93.02 | 1 | 30.27 | 1.20 | 0.37 | 0.47 | −0.01 | −0.10 | 1.93 |

| id | event | time | Body weight | Distress score | Burrowing | Nesting | Temperature | Body weight points | Distress score points | Burrowing points | Nesting points | Temperature points | LPS |
|---|---|---|---|---|---|---|---|---|---|---|---|---|---|
| BS53 | 1 | 2.25 | −16.21 | 7 | −95.93 | 1 | 30.57 | 0.98 | 0.37 | 0.50 | −0.01 | −0.12 | 1.72 |
| BS53 | 1 | 3.25 | −20.00 | 7 | −93.60 | 1 | 31.10 | 1.60 | 0.37 | 0.48 | −0.01 | −0.14 | 2.30 |
| BS53 | 1 | 10.25 | −4.48 | 0 | 1.74 | 3 | 30.90 | −0.94 | −1.15 | −0.59 | 0.00 | −0.13 | −2.80 |
| BS55 | 0 | 0.25 | −0.82 | 2 | −15.44 | 1 | 31.77 | −1.54 | −0.72 | −0.39 | −0.01 | −0.16 | −2.82 |
| BS55 | 0 | 17.25 | 6.12 | 0 | 34.23 | 5 | 30.53 | −2.68 | −1.15 | −0.95 | 0.02 | −0.11 | −4.87 |
| BS63 | 1 | 0.25 | −20.20 | 14 | −97.27 | 1 | 28.07 | 1.63 | 1.88 | 0.52 | −0.01 | −0.02 | 4.00 |
| BS63 | 1 | 1.25 | −18.57 | 4 | −98.18 | 2 | 29.53 | 1.36 | −0.28 | 0.53 | 0.00 | −0.08 | 1.53 |
| BS63 | 1 | 2.25 | −16.29 | 4 | −95.45 | 2 | 28.67 | 0.99 | −0.28 | 0.50 | 0.00 | −0.04 | 1.16 |
| BS63 | 1 | 3.25 | −15.64 | 4 | −97.27 | 1 | 28.63 | 0.88 | −0.28 | 0.52 | −0.01 | −0.04 | 1.07 |
| BS63 | 1 | 12.25 | −1.95 | 0 | 10.00 | 1 | 28.77 | −1.35 | −1.15 | −0.68 | −0.01 | −0.05 | −3.24 |
| BS64 | 0 | 0.25 | −11.66 | 4 | −66.50 | 4 | 29.20 | 0.23 | −0.28 | 0.18 | 0.01 | −0.06 | 0.07 |
| BS64 | 0 | 17.25 | −4.24 | 0 | 0.00 | 4 | 29.47 | −0.98 | −1.15 | −0.57 | 0.01 | −0.07 | −2.76 |
| BS65 | 0 | 0.25 | −12.83 | 4 | −4.50 | 5 | 28.90 | 0.43 | −0.28 | −0.52 | 0.02 | −0.05 | −0.41 |
| BS65 | 0 | 17.25 | −5.26 | 2 | −58.00 | 4 | 29.53 | −0.81 | −0.72 | 0.08 | 0.01 | −0.08 | −1.51 |
| BS71 | 1 | 0.25 | −15.41 | 17 | −94.22 | 1 | 25.33 | 0.85 | 2.53 | 0.49 | −0.01 | 0.08 | 3.94 |
| BS71 | 1 | 1.25 | −13.16 | 13 | −100.00 | 1 | 28.37 | 0.48 | 1.66 | 0.55 | −0.01 | −0.03 | 2.65 |
| BS71 | 1 | 2.25 | −12.03 | 7 | −99.42 | 1 | 27.10 | 0.29 | 0.37 | 0.54 | −0.01 | 0.02 | 1.21 |
| BS71 | 1 | 3.25 | −12.41 | 7 | −98.84 | 3 | 28.33 | 0.36 | 0.37 | 0.54 | 0.00 | −0.03 | 1.23 |
| BS71 | 1 | 6.25 | −9.77 | 2 | −87.86 | 2 | 29.07 | −0.07 | −0.72 | 0.41 | 0.00 | −0.06 | −0.44 |
| BS72 | 1 | 0.25 | −20.89 | 12 | −99.47 | 1 | 27.20 | 1.74 | 1.45 | 0.54 | −0.01 | 0.01 | 3.74 |
| BS72 | 1 | 1.25 | −19.86 | 7 | −88.42 | 1 | 28.70 | 1.58 | 0.37 | 0.42 | −0.01 | −0.04 | 2.31 |
| BS72 | 1 | 2.25 | −17.47 | 7 | −100.00 | 1 | 27.27 | 1.18 | 0.37 | 0.55 | −0.01 | 0.01 | 2.10 |
| BS72 | 1 | 3.25 | −15.75 | 7 | −95.79 | 1 | 28.10 | 0.90 | 0.37 | 0.50 | −0.01 | −0.02 | 1.74 |
| BS72 | 1 | 6.25 | −10.96 | 4 | −8.42 | 3 | 29.17 | 0.12 | −0.28 | −0.47 | 0.00 | −0.06 | −0.70 |
| BS73 | 0 | 0.25 | −7.41 | 2 | −10.20 | 1 | 27.27 | −0.46 | −0.72 | −0.45 | −0.01 | 0.01 | −1.63 |
| BS73 | 0 | 17.25 | −0.74 | 2 | −16.84 | 3 | 29.60 | −1.55 | −0.72 | −0.38 | 0.00 | −0.08 | −2.72 |
| BS74 | 1 | 0.25 | −20.65 | 18 | −86.50 | 1 | 26.67 | 1.71 | 2.75 | 0.40 | −0.01 | 0.03 | 4.88 |
| BS74 | 1 | 1.25 | −16.67 | 9 | −89.50 | 1 | 27.57 | 1.05 | 0.80 | 0.43 | −0.01 | 0.00 | 2.27 |
| BS74 | 1 | 2.25 | −14.49 | 4 | −61.50 | 1 | 27.17 | 0.70 | −0.28 | 0.12 | −0.01 | 0.01 | 0.54 |
| BS74 | 1 | 16.25 | −4.35 | 2 | 0.00 | 5 | 29.00 | −0.96 | −0.72 | −0.57 | 0.02 | −0.06 | −2.28 |
| BS75 | 1 | 0.25 | −20.79 | 14 | −100.00 | 1 | 25.43 | 1.73 | 1.88 | 0.55 | −0.01 | 0.08 | 4.23 |
| BS75 | 1 | 1.25 | −18.64 | 7 | −100.00 | 1 | 26.77 | 1.38 | 0.37 | 0.55 | −0.01 | 0.03 | 2.31 |
| BS75 | 1 | 2.25 | −19.35 | 7 | −100.00 | 1 | 27.50 | 1.49 | 0.37 | 0.55 | −0.01 | 0.00 | 2.40 |
| BS75 | 1 | 3.25 | −16.85 | 7 | −59.57 | 1 | 28.50 | 1.08 | 0.37 | 0.10 | −0.01 | −0.04 | 1.50 |
| BS75 | 1 | 14.25 | −12.54 | 4 | 6.38 | 3 | 29.00 | 0.38 | −0.28 | −0.64 | 0.00 | −0.06 | −0.59 |
| BS76 | 0 | 0.25 | −17.59 | 7 | −98.50 | 1 | 27.60 | 1.20 | 0.37 | 0.53 | −0.01 | 0.00 | 2.09 |
| BS76 | 0 | 17.25 | −2.07 | 2 | 0.00 | 3 | 28.63 | −1.34 | −0.72 | −0.57 | 0.00 | −0.04 | −2.66 |
| BS77 | 0 | 0.25 | −8.12 | 2 | −41.95 | 4 | 28.23 | −0.35 | −0.72 | −0.10 | 0.01 | −0.03 | −1.18 |
| BS77 | 0 | 17.25 | 3.32 | 2 | 14.94 | 4 | 29.57 | −2.22 | −0.72 | −0.73 | 0.01 | −0.08 | −3.73 |
| BS82 | 0 | 0.25 | 0.00 | 2 | −0.51 | 4 | 28.07 | −1.67 | −0.72 | −0.56 | 0.01 | −0.02 | −2.96 |
| BS82 | 0 | 17.25 | −3.09 | 0 | 1.52 | 4 | 28.53 | −1.17 | −1.15 | −0.58 | 0.01 | −0.04 | −2.93 |
| BS83 | 0 | 0.25 | −1.83 | 2 | 7.10 | 3 | 27.93 | −1.37 | −0.72 | −0.64 | 0.00 | −0.02 | −2.75 |
| BS83 | 0 | 17.25 | −4.76 | 0 | −15.98 | 4 | 28.50 | −0.89 | −1.15 | −0.39 | 0.01 | −0.04 | −2.46 |
| BS84 | 0 | 0.25 | −2.29 | 2 | −14.29 | 4 | 28.13 | −1.30 | −0.72 | −0.41 | 0.01 | −0.02 | −2.44 |
| BS84 | 0 | 17.25 | −3.82 | 0 | −4.76 | 4 | 28.70 | −1.05 | −1.15 | −0.51 | 0.01 | −0.04 | −2.75 |

Note: event = 0 represents survivors, event = 1 represents non-survivors; time = days until death/euthanasia + 0.25 (0.25 = the last observation, made on the day of death/euthanasia); measured value = the variable value as recorded at this observation; points = each variable's contribution to the LPS; LPS = linear predictor score for this observation, the sum of the five points.

### Table S3.

**AutoScore table showing interval-based score assignments for the three highest-ranked variables.** (training set: 28 animals, n = 81 observations).

| variables | intervals | n | events | event rate | time to events (median) | HR | log_HR | score assigned |
|---|---|---|---|---|---|---|---|---|
| Body weight | < −14.5 | 31 | 26 | 0.84 | 1.25 | 11.34 | 2.43 | 40 |
| Body weight | −14.5 to −6.64 | 17 | 13 | 0.76 | 2.25 | 9.32 | 2.23 | 30 |
| Body weight | ≥ −6.64 | 33 | 8 | 0.24 | 9.25 | 1 | 0 | 0 |
| Distress score | < 5 | 46 | 18 | 0.39 | 6.25 | 1 | 0 | 0 |
| Distress score | 5 to 13 | 26 | 20 | 0.77 | 1.75 | 1.92 | 0.65 | 10 |
| Distress score | ≥ 13 | 9 | 9 | 1.00 | 0.25 | 17.37 | 2.85 | 40 |
| Burrowing | < −69 | 35 | 29 | 0.83 | 1.25 | 4.49 | 1.50 | 20 |
| Burrowing | −69 to −23.9 | 14 | 9 | 0.64 | 3.25 | 2.16 | 0.77 | 10 |
| Burrowing | ≥ −23.9 | 32 | 9 | 0.28 | 8.25 | 1 | 0 | 0 |

Note: n = total observations in the interval, defined by interval's value; events = observations belong to non-survivors; event rate = proportion of observations from non-survivors; time to events = days until death/euthanasia + 0.25; HR = hazard ratio; log_HR = natural log of the hazard ratio (relative to the lowest-risk bin of that variable); score assigned = integer points proportional to the bin's log_HR.

### Table S4.

**AutoScore (AS) calculation, showing each variable's contribution to final score.**

| id | event | time | Body weight | Distress score | Burrowing | Body weight points | Distress score points | Burrowing points | AutoScore |
|---|---|---|---|---|---|---|---|---|---|
| BS108b | 1 | 0.25 | −22.37 | 14 | −100.00 | 40 | 40 | 20 | 100 |
| BS108b | 1 | 1.25 | −17.43 | 9 | −99.50 | 40 | 10 | 20 | 70 |
| BS108b | 1 | 2.25 | −13.16 | 7 | −62.00 | 30 | 10 | 10 | 50 |
| BS108b | 1 | 3.25 | −10.20 | 4 | −22.00 | 30 | 0 | 0 | 30 |
| BS108b | 1 | 8.25 | −6.25 | 2 | 0.00 | 0 | 0 | 0 | 0 |
| BS109 | 0 | 0.25 | −3.78 | 0 | −30.00 | 0 | 0 | 10 | 10 |
| BS109 | 0 | 17.25 | 0.00 | 0 | −24.00 | 0 | 0 | 10 | 10 |
| BS110 | 0 | 0.25 | −17.26 | 7 | −65.82 | 40 | 10 | 10 | 60 |
| BS110 | 0 | 17.25 | −6.51 | 2 | −17.35 | 0 | 0 | 0 | 0 |
| BS111 | 0 | 0.25 | −24.41 | 12 | −93.00 | 40 | 10 | 20 | 70 |
| BS111 | 0 | 17.25 | 0.68 | 2 | −9.00 | 0 | 0 | 0 | 0 |
| BS112 | 0 | 0.25 | −17.12 | 7 | −96.50 | 40 | 10 | 20 | 70 |
| BS112 | 0 | 17.25 | −0.34 | 2 | −2.00 | 0 | 0 | 0 | 0 |

| id | event | time | Body weight | Distress score | Burrowing | Body weight points | Distress score points | Burrowing points | AutoScore |
|---|---|---|---|---|---|---|---|---|---|
| BS113 | 1 | 0.25 | −20.81 | 9 | −94.74 | 40 | 10 | 20 | 70 |
| BS113 | 1 | 1.25 | −16.77 | 4 | −92.76 | 40 | 0 | 20 | 60 |
| BS113 | 1 | 2.25 | −18.01 | 2 | −95.39 | 40 | 0 | 20 | 60 |
| BS113 | 1 | 3.25 | −19.25 | 4 | −95.39 | 40 | 0 | 20 | 60 |
| BS113 | 1 | 5.25 | −11.18 | 4 | −58.55 | 30 | 0 | 10 | 40 |
| BS114 | 0 | 0.25 | −5.98 | 2 | −66.90 | 0 | 0 | 10 | 10 |
| BS114 | 0 | 17.25 | 0.00 | 2 | 18.62 | 0 | 0 | 0 | 0 |
| BS133 | 1 | 0.25 | −20.75 | 12 | −95.96 | 40 | 10 | 20 | 70 |
| BS133 | 1 | 7.25 | −0.38 | 0 | 1.01 | 0 | 0 | 0 | 0 |
| BS136 | 0 | 0.25 | −1.07 | 0 | −5.73 | 0 | 0 | 0 | 0 |
| BS136 | 0 | 17.25 | −2.14 | 0 | −16.15 | 0 | 0 | 0 | 0 |
| BS137 | 1 | 0.25 | −17.41 | 25 | −100.00 | 40 | 40 | 20 | 100 |
| BS137 | 1 | 1.25 | −14.07 | 7 | −79.19 | 30 | 10 | 20 | 60 |
| BS137 | 1 | 2.25 | −11.11 | 7 | −78.68 | 30 | 10 | 20 | 60 |
| BS137 | 1 | 3.25 | −13.33 | 7 | −87.82 | 30 | 10 | 20 | 60 |
| BS137 | 1 | 7.25 | −5.56 | 0 | −18.78 | 0 | 0 | 0 | 0 |
| BS139 | 0 | 0.25 | −4.01 | 0 | −4.02 | 0 | 0 | 0 | 0 |
| BS139 | 0 | 17.25 | 3.65 | 0 | 0.50 | 0 | 0 | 0 | 0 |
| BS140 | 0 | 0.25 | −12.41 | 8 | −98.34 | 30 | 10 | 20 | 60 |
| BS140 | 0 | 17.25 | −0.35 | 2 | 9.39 | 0 | 0 | 0 | 0 |
| BS141 | 0 | 0.25 | −16.13 | 8 | −96.00 | 40 | 10 | 20 | 70 |
| BS141 | 0 | 17.25 | −3.94 | 0 | 0.00 | 0 | 0 | 0 | 0 |
| BS142 | 1 | 0.25 | −20.16 | 18 | −100.00 | 40 | 40 | 20 | 100 |
| BS142 | 1 | 3.25 | −5.14 | 2 | 7.06 | 0 | 0 | 0 | 0 |
| BS144 | 1 | 0.25 | −20.38 | 18 | −99.26 | 40 | 40 | 20 | 100 |
| BS144 | 1 | 1.25 | −19.62 | 7 | −97.79 | 40 | 10 | 20 | 70 |
| BS144 | 1 | 2.25 | −16.54 | 7 | −81.62 | 40 | 10 | 20 | 70 |
| BS144 | 1 | 3.25 | −15.77 | 7 | −90.44 | 40 | 10 | 20 | 70 |
| BS144 | 1 | 10.25 | 1.15 | 0 | 8.09 | 0 | 0 | 0 | 0 |
| BS145 | 1 | 0.25 | −15.61 | 18 | −92.64 | 40 | 40 | 20 | 100 |
| BS145 | 1 | 1.25 | −17.28 | 13 | −86.50 | 40 | 40 | 20 | 100 |
| BS145 | 1 | 2.25 | −18.27 | 9 | −87.12 | 40 | 10 | 20 | 70 |
| BS145 | 1 | 3.25 | −15.95 | 7 | −98.16 | 40 | 10 | 20 | 70 |
| BS145 | 1 | 7.25 | −6.64 | 0 | −23.93 | 30 | 0 | 10 | 40 |
| BS146 | 1 | 0.25 | −21.28 | 18 | −94.83 | 40 | 40 | 20 | 100 |
| BS146 | 1 | 5.25 | −6.74 | 0 | 4.60 | 30 | 0 | 0 | 30 |
| BS164 | 1 | 0.25 | −21.46 | 14 | −100.00 | 40 | 40 | 20 | 100 |
| BS164 | 1 | 1.25 | −18.88 | 9 | −97.11 | 40 | 10 | 20 | 70 |
| BS164 | 1 | 2.25 | −12.45 | 5 | −62.43 | 30 | 10 | 10 | 50 |
| BS164 | 1 | 12.25 | 0.86 | 0 | 15.61 | 0 | 0 | 0 | 0 |
| BS165 | 0 | 0.25 | 0.00 | 0 | 93.98 | 0 | 0 | 0 | 0 |
| BS165 | 0 | 17.25 | −1.51 | 0 | −51.81 | 0 | 0 | 10 | 10 |
| BS166 | 0 | 0.25 | 0.35 | 2 | 53.60 | 0 | 0 | 0 | 0 |
| BS166 | 0 | 17.25 | −1.74 | 0 | 49.60 | 0 | 0 | 0 | 0 |
| BS167 | 0 | 0.25 | 5.15 | 2 | −29.00 | 0 | 0 | 10 | 10 |
| BS167 | 0 | 17.25 | 5.15 | 0 | −5.00 | 0 | 0 | 0 | 0 |
| BS168 | 0 | 0.25 | −5.56 | 5 | −79.79 | 0 | 10 | 20 | 30 |

| id | event | time | Body weight | Distress score | Burrowing | Body weight points | Distress score points | Burrowing points | AutoScore |
|---|---|---|---|---|---|---|---|---|---|
| BS168 | 0 | 17.25 | 4.17 | 0 | −2.13 | 0 | 0 | 0 | 0 |
| BS169 | 0 | 0.25 | −1.56 | 0 | −19.00 | 0 | 0 | 0 | 0 |
| BS169 | 0 | 17.25 | 1.56 | 0 | −7.50 | 0 | 0 | 0 | 0 |
| BS51 | 0 | 0.25 | −22.81 | 12 | −95.74 | 40 | 10 | 20 | 70 |
| BS51 | 0 | 17.25 | −0.35 | 0 | 6.38 | 0 | 0 | 0 | 0 |
| BS52 | 1 | 0.25 | −22.46 | 12 | −100.00 | 40 | 10 | 20 | 70 |
| BS52 | 1 | 1.25 | −18.25 | 7 | −98.50 | 40 | 10 | 20 | 70 |
| BS52 | 1 | 2.25 | −11.23 | 4 | −56.00 | 30 | 0 | 10 | 40 |
| BS52 | 1 | 3.25 | −10.18 | 2 | −69.00 | 30 | 0 | 10 | 40 |
| BS52 | 1 | 12.25 | −4.21 | 0 | −62.50 | 0 | 0 | 10 | 10 |
| BS53 | 1 | 0.25 | −14.14 | 15 | −94.19 | 30 | 40 | 20 | 90 |
| BS53 | 1 | 1.25 | −17.59 | 7 | −93.02 | 40 | 10 | 20 | 70 |
| BS53 | 1 | 2.25 | −16.21 | 7 | −95.93 | 40 | 10 | 20 | 70 |
| BS53 | 1 | 3.25 | −20.00 | 7 | −93.60 | 40 | 10 | 20 | 70 |
| BS53 | 1 | 10.25 | −4.48 | 0 | 1.74 | 0 | 0 | 0 | 0 |
| BS55 | 0 | 0.25 | −0.82 | 2 | −15.44 | 0 | 0 | 0 | 0 |
| BS55 | 0 | 17.25 | 6.12 | 0 | 34.23 | 0 | 0 | 0 | 0 |
| BS63 | 1 | 0.25 | −20.20 | 14 | −97.27 | 40 | 40 | 20 | 100 |
| BS63 | 1 | 1.25 | −18.57 | 4 | −98.18 | 40 | 0 | 20 | 60 |
| BS63 | 1 | 2.25 | −16.29 | 4 | −95.45 | 40 | 0 | 20 | 60 |
| BS63 | 1 | 3.25 | −15.64 | 4 | −97.27 | 40 | 0 | 20 | 60 |
| BS63 | 1 | 12.25 | −1.95 | 0 | 10.00 | 0 | 0 | 0 | 0 |
| BS64 | 0 | 0.25 | −11.66 | 4 | −66.50 | 30 | 0 | 10 | 40 |
| BS64 | 0 | 17.25 | −4.24 | 0 | 0.00 | 0 | 0 | 0 | 0 |
| BS65 | 0 | 0.25 | −12.83 | 4 | −4.50 | 30 | 0 | 0 | 30 |
| BS65 | 0 | 17.25 | −5.26 | 2 | −58.00 | 0 | 0 | 10 | 10 |
| BS71 | 1 | 0.25 | −15.41 | 17 | −94.22 | 40 | 40 | 20 | 100 |
| BS71 | 1 | 1.25 | −13.16 | 13 | −100.00 | 30 | 40 | 20 | 90 |
| BS71 | 1 | 2.25 | −12.03 | 7 | −99.42 | 30 | 10 | 20 | 60 |
| BS71 | 1 | 3.25 | −12.41 | 7 | −98.84 | 30 | 10 | 20 | 60 |
| BS71 | 1 | 6.25 | −9.77 | 2 | −87.86 | 30 | 0 | 20 | 50 |
| BS72 | 1 | 0.25 | −20.89 | 12 | −99.47 | 40 | 10 | 20 | 70 |
| BS72 | 1 | 1.25 | −19.86 | 7 | −88.42 | 40 | 10 | 20 | 70 |
| BS72 | 1 | 2.25 | −17.47 | 7 | −100.00 | 40 | 10 | 20 | 70 |
| BS72 | 1 | 3.25 | −15.75 | 7 | −95.79 | 40 | 10 | 20 | 70 |
| BS72 | 1 | 6.25 | −10.96 | 4 | −8.42 | 30 | 0 | 0 | 30 |
| BS73 | 0 | 0.25 | −7.41 | 2 | −10.20 | 30 | 0 | 0 | 30 |
| BS73 | 0 | 17.25 | −0.74 | 2 | −16.84 | 0 | 0 | 0 | 0 |
| BS74 | 1 | 0.25 | −20.65 | 18 | −86.50 | 40 | 40 | 20 | 100 |
| BS74 | 1 | 1.25 | −16.67 | 9 | −89.50 | 40 | 10 | 20 | 70 |
| BS74 | 1 | 2.25 | −14.49 | 4 | −61.50 | 30 | 0 | 10 | 40 |
| BS74 | 1 | 16.25 | −4.35 | 2 | 0.00 | 0 | 0 | 0 | 0 |
| BS75 | 1 | 0.25 | −20.79 | 14 | −100.00 | 40 | 40 | 20 | 100 |
| BS75 | 1 | 1.25 | −18.64 | 7 | −100.00 | 40 | 10 | 20 | 70 |
| BS75 | 1 | 2.25 | −19.35 | 7 | −100.00 | 40 | 10 | 20 | 70 |
| BS75 | 1 | 3.25 | −16.85 | 7 | −59.57 | 40 | 10 | 10 | 60 |
| BS75 | 1 | 14.25 | −12.54 | 4 | 6.38 | 30 | 0 | 0 | 30 |

| id | event | time | Body weight | Distress score | Burrowing | Body weight points | Distress score points | Burrowing points | AutoScore |
|---|---|---|---|---|---|---|---|---|---|
| BS76 | 0 | 0.25 | −17.59 | 7 | −98.50 | 40 | 10 | 20 | 70 |
| BS76 | 0 | 17.25 | −2.07 | 2 | 0.00 | 0 | 0 | 0 | 0 |
| BS77 | 0 | 0.25 | −8.12 | 2 | −41.95 | 30 | 0 | 10 | 40 |
| BS77 | 0 | 17.25 | 3.32 | 2 | 14.94 | 0 | 0 | 0 | 0 |
| BS82 | 0 | 0.25 | 0.00 | 2 | −0.51 | 0 | 0 | 0 | 0 |
| BS82 | 0 | 17.25 | −3.09 | 0 | 1.52 | 0 | 0 | 0 | 0 |
| BS83 | 0 | 0.25 | −1.83 | 2 | 7.10 | 0 | 0 | 0 | 0 |
| BS83 | 0 | 17.25 | −4.76 | 0 | −15.98 | 0 | 0 | 0 | 0 |
| BS84 | 0 | 0.25 | −2.29 | 2 | −14.29 | 0 | 0 | 0 | 0 |
| BS84 | 0 | 17.25 | −3.82 | 0 | −4.76 | 0 | 0 | 0 | 0 |

Note: event = 0 represents survivors, event = 1 represents non-survivors; time = days until death/euthanasia + 0.25 (0.25 = last observation, made on the day of death/euthanasia); measured value = the variable value as recorded at this observation; points = each variable's contribution to the final score, determined by the interval its value falls in as shown in Table S3; AS = AutoScore for this observation (the sum of the three points).

**Data S1. (not included in this file; available at Zenodo, https://doi.org/10.5281/zenodo.25239372)**

**Analysis code and data.** ZIP archive with four files: all_data_merged_long_format.xlsx, the 117 analyzed observations of the 40 mice (one row per observation); digital_twin_cohorts.py, the Python script that generates the digital-twin cohorts (Fig. 1, fig. S1 and table S1); risk_scores_and_SurvSHAP.R, the R script for the Cox-PH model, LPS, AS, cut-off selection and SurvSHAP(t) (Figs. 2 and 3, figs. S2 to S5, Tables 1, 2 and 3, and tables S2 to S4); and README.txt, which describes the variables, the order in which to run the scripts and their outputs.
